# Disruption of *Streptococcus pneumoniae gtfA* is associated with increased nasopharyngeal bacterial burden in murine models

**DOI:** 10.64898/2026.12.17.774708

**Authors:** Kate P. Whyte, Kimberley T. McLean, James C. Paton, Anna E. Sheppard, Erin B. Brazel

## Abstract

The broad metabolic capacity of *Streptococcus pneumoniae* can contribute to colonisation and infection, but the precise molecular factors responsible are not fully understood. Previous studies have described defects in transporter components of the raffinose-family oligosaccharide (RFO) utilisation system that were associated with differences in bacterial distribution during murine infection. Here, we investigated the role of the intracellular sucrose phosphorylase of this catabolic pathway, *gtfA*, during murine models of infection. Loss of *gtfA* in both the *S. pneumoniae* D39 and EF3030 strains was associated with an increased number of pneumococci in the nose of mice, suggesting that this defect may promote survival during colonisation. We further show *in vitro* that disruption of *gtfA* is associated altered capsule abundance and increased adherence to nasopharyngeal cells under raffinose-supplemented conditions in EF3030. To assess prevalence of putative loss-of-function mutations we analysed >20,000 pneumococcal genomes from the Global Pneumococcal Sequencing database. *gtfA* contained nonsense mutations in 248 isolates, compared with 0-56 isolates with nonsense mutations for other members of the raffinose-family oligosaccharide (RFO) utilisation pathway. Although the predicted loss-of-function *gtfA* variants were predominantly in serotype 3 ST180 sequences, they were not exclusive to this lineage, appearing over many years and in isolates distributed globally. Taken together, these findings identify a potential association between *gtfA* and increased nasopharyngeal bacterial burden using murine models.

**IMPORTANCE:** *Streptococcus pneumoniae* are bacteria that commonly live in the nose without causing harm but can spread to cause a range of infections of the ears, lungs, blood and/or brain. *S. pneumoniae* respond to nutrients inside different host niches. In this study, we identified that loss of a protein involved in one *S. pneumoniae* nutrient utilisation pathway changes how the bacteria behave in the nose. The significance of our research is in understanding how *S. pneumoniae* establishes itself in its host and could support the development of new ways to prevent or treat pneumococcal colonisation.

## INTRODUCTION

*Streptococcus pneumoniae* is frequently carried in the nasopharynx and mucosal epithelium of the upper respiratory tract. Here, this organism generally exists as an asymptomatic coloniser, occurring at rates of approximately 20 to 40% of healthy children and 5 to 10% of healthy adults (1). Carriage rates can vary widely between geographical regions, study sites and may be further elevated in specific high-transmission settings, such as childcare (2, 3). Persistent carriage can promote the low-level and long-lasting transmission of the pneumococcus to other hosts (4). It is also from the nasopharynx that the pneumococcus can disseminate to infect other host niches, to cause localised infections such as otitis media (middle ear infection) or pneumonia (lung infection), and/or transit to the blood (bacteraemia) and brain (meningitis) to cause invasive pneumococcal diseases (IPD), the latter of which are associated with high case fatality rates.

The mechanisms that dictate the progression from nasal colonisation to disease are not well understood. However, many studies report that a close link exists between carbohydrate utilisation systems and S*. pneumoniae* pathogenesis (5–8). The pneumococcus has an extensive carbohydrate metabolic profile, with the capacity to utilise 32 different carbohydrates acquired through 21 phosphoenolpyruvate phosphotransferase system transporters (PTSs) and eight ATP-binding cassette (ABC) transporters (9). Uptake of raffinose-family oligosaccharides (RFOs) is mediated by an ABC transporter comprising a solute-binding protein (RafE) (10), putative permease (RafFG), an ATP-binding protein (RafK), and two putative transcriptional regulators (RafR and RafS). Once internalised, cytosolic enzymes sequentially act to depolymerise RFOs into their constituent monosaccharides. These include an α-galactosidase (Aga) that produces galactose and sucrose (11) and a sucrose phosphorylase (GtfA) that cleaves this sucrose yielding -D-glucose-1-phosphate (α-Glc1P) and fructose (12). Previous studies from our laboratory have described clinical isolates with defects in this pathway, notably in the regulator and importer components, *rafR*, *rafK* and *rafE* (8, 13). These variants were associated with differences in bacterial burden across host sites during murine infection, suggesting a role in pathogenesis. Given that defects in multiple uptake components of this pathway have been identified in clinical isolates and linked to differences during murine infection, we sought to determine the contribution of the downstream component, GtfA. In this study, we used murine models of infection and demonstrate that strains lacking *gtfA* display altered colonisation of the nasopharynx, capsule-associated surface properties and host-cell interactions.

## MATERIALS AND METHODS

### Bacterial Strains and Growth Conditions

The *S. pneumoniae* clinical isolates used in this study are the virulent laboratory strain, *S. pneumoniae* D39 (serotype 2 ST595), and a well-established colonisation strain EF3030 (serotype 19F, ST43). Bacteria were routinely grown on Columbia agar base (Oxoid) supplemented with 5% (vol/vol) defibrinated horse blood (Australian Ethical Biologicals) and incubated at 37 °C, 5% CO2 for 16-20 hours. Strain growth for animal challenge experiments was performed by culturing 100-200 mL of the required bacterial strains in 20% horse Serum Broth at a starting optical density at 600 nm (OD600) of 0.05, until mid-log phase (OD600 = 0.10). Mid-log cultures were concentrated and stored as aliquots at –80 °C.

### Growth Assays

Growth assays were performed in 96-well flat bottom microtiter plates (Costar). Strains were cultured overnight on solid medium as described above and then inoculated at a starting optical density at 600 nm (OD600) of 0.05 in Chemically Defined Media (CDM) supplemented with either 0.5% glucose, 0.5% galactose or 0.5% raffinose as previously described (7). The OD600 was measured in a SpectroSTAR Omega spectrophotometer (BMG Labtech) every 30 minutes over a 24 hr period. Assays were performed in biological triplicate with at least three technical replicates.

### Mutagenesis

An isogenic deletion strain harbouring a deletion of the *gtfA* gene was constructed in *S. pneumoniae* D39 and EF3030 strains. This was performed using the Janus Cassette/rpsL System as previously described (14, 15). This resulted in two strains, D39Δ*gtfA::Janus* and EF3030Δ*gtfA::Janus*. Primers are detailed in **Table 1**. Oligonucleotide primers were purchased from Sigma Aldrich. PCR products were purified using the QIAquick PCR Purification Kit (Qiagen) as per the manufacturer’s instructions.

**TABLE 1.**
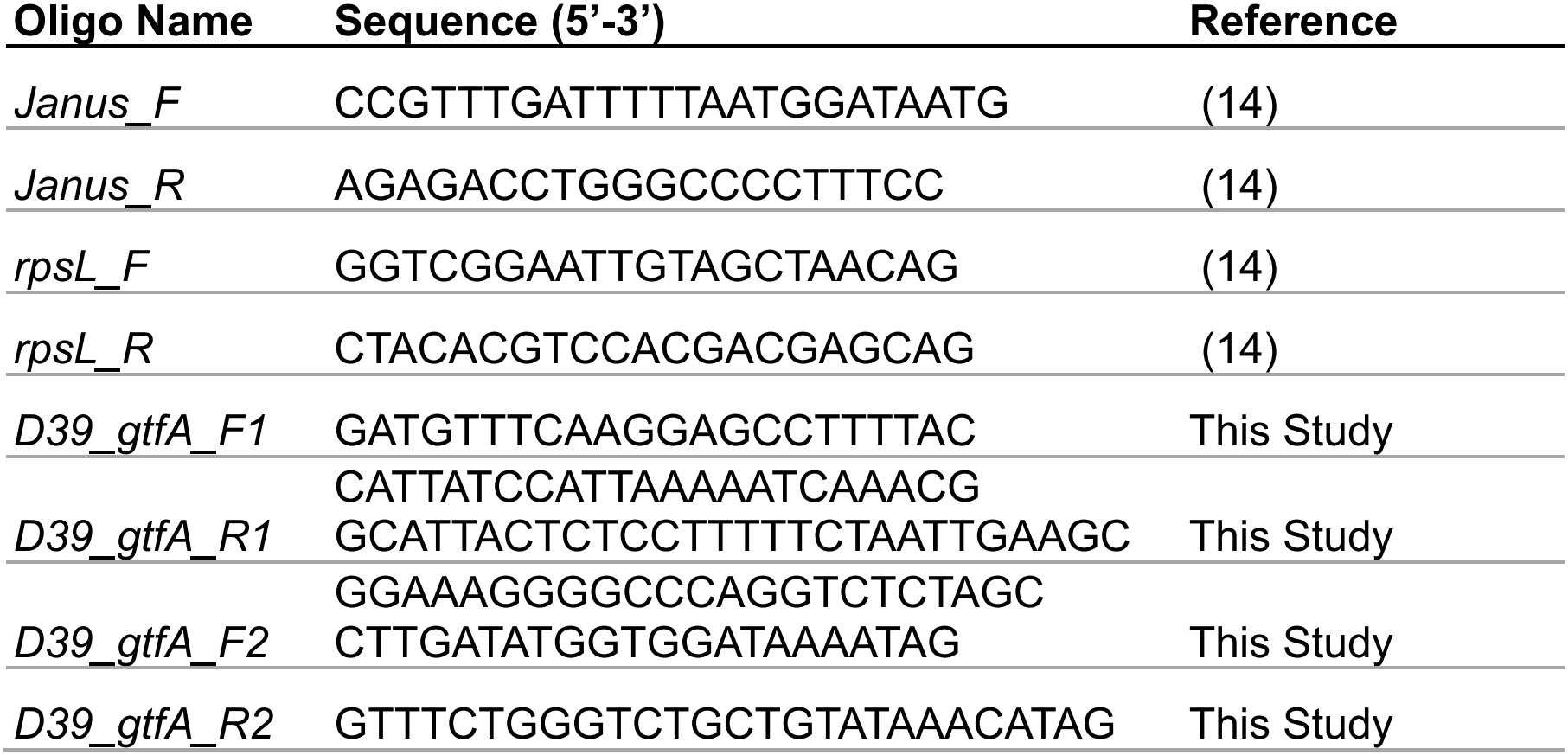
Oligonucleotide primers used in this study.

### Murine Infection Models

All animal experiments were approved by the University of Adelaide Animal Ethics Committee (Ethics approval S-2025-008). Groups of six or seven, female outbred 4- to 6-week-old Swiss (CD-1) mice were anesthetised by intraperitoneal injection (10 µL/g body weight) of a solution comprising 0.8 mg/mL xylazine and 8 mg/mL ketamine. D39 strain studies were performed as two independent experiments where mice were intranasally challenged with ∼ 1 *×* 10^7^ colony forming units (CFU) of bacteria in a total of 50 µL serum broth, as previously described (16). For EF3030 strain studies, mice were intranasally challenged with ∼ 7 *×* 10^7^ CFU in a total of 25 µL. Inoculation doses were retrospectively confirmed by serial dilution and plating on blood agar. At 24 hrs after infection, mice were euthanised by CO_2_ asphyxiation and the blood, lungs, brain, nose, and ears were harvested. Tissues were disrupted by homogenisation in a Precellys tissue homogeniser in 1 mL 1× PBS and pneumococci were enumerated by serial dilution and spot plating on blood agar plates containing 10 µg/mL gentamicin, as previously described (7). Statistical significance was determined by non-parametric Mann-Whitney *U* test, where *P* values less than 0.05 were considered statistically significant.

### Adherence assays

Pneumococcal adherence was assessed using Detroit 562 human nasopharyngeal carcinoma cells as previously described (7, 17). Detroit cells were routinely cultured in Dulbecco’s modified Eagle’s medium (DMEM) supplemented with 10% fetal calf serum (FCS), 100 µg/mL streptomycin and 100 U/mL penicillin at 37 °C in 5% CO2. Once cells reached confluency they were detached from flasks using 0.05% Trypsin. Wells of 24-well plates were then seeded at 4 × 10^5^ cells per well in DMEM with 10% FCS, but without antibiotic supplementation, and again grown overnight to confluency. *S. pneumoniae* strains were plated on solid media as described above and cultured in CDM with 0.5% Glucose or 0.5% Raffinose in 37 °C with 5% CO2 for ∼3.5 hrs (mid-log). Cultures were pelleted at 3,273 × *g* for 10 mins at 4 °C and resuspended in CDM with the respective carbon sources, to an OD600 of 0.2. Detroit cell monolayers were then seeded with 500 µL of bacterial suspension (OD600 0.2) and incubated at 37 °C with 5% CO2 for 2 hours. The number of bacteria adhered to the Detroit cells was determined by first washing wells with plain DMEM and then detaching from the plate with 500 µL of 0.25% trypsin. After a 5-minute incubation at room temperature, 400 µL of 0.1% Triton X-100 was added and wells were vigorously pipetted up and down. Before the 2 hr incubation and after detaching cells, 40 µL from each well was serially diluted and 25 µL was spot plated in duplicate on BA. BA Plates were incubated overnight at 37 °C with 5% CO2, and colonies enumerated the following morning to calculate adherent bacteria (CFU/mL). Bacterial counts were obtained prior to incubation to confirm comparable inocula between assays. Assays were performed in at least technical duplicate, and biological triplicate. Statistical analysis was performed using two-tailed Student’s *t* test, where *P* values of <0.05 were deemed statistically significant.

### FITC Dextran Exclusion Assays

To assess apparent capsule-associated exclusion zone dimension of the EF3030 strains when cultured in either glucose or raffinose rich CDM, a modified dextran exclusion assay was performed as previously described (18). Briefly, FITC Dextran 2,000 kDa (Sigma) was used to detect the total bacterial size, inclusive of capsule, as a shadow. However, rather than phase contrast microscopy, Nile Red was used to visualise the membrane lipids alongside the FITC dextran. Capsule thickness (or width) was then determined by overlaying the Nile Red and FITC channels (**Figure 5A).** The Fiji macro plugin, programmed by Eichner et. al 2025 was then used to analyse changes in channel signal intensities across a perpendicular line, drawn across each cell (18). EF3030*rpsL* and EF3030*gtfA::Janus* strains were cultured for 8 hrs, before being stained with 0.1 mM Nile Red in PBS, and 2 mg/mL 2,000 kDa FITC-dextran in PBS. Stained cells were then placed onto agarose pads to minimise motion. Slides were imaged on a Zeiss LSM980 Confocal microscope using a 60× objective. Approximately 80 cells were measured for each strain and condition. Statistical analysis was performed using two-tailed Student’s *t*-test, where *P* values of <0.05 were deemed statistically significant.

### Truncation and residue conservation analyses

A snapshot of the Global Pneumococcal Sequencing (GPS) project database was downloaded on 21^st^ June 2024 (13, 19). This consisted of 20,824 pneumococcal whole-genome sequences and corresponding metadata. A local Blast database was generated for each of the 20,824 genome assemblies using BLAST+ v2.14.0 (20). Each database was queried for each of the D39 proteins detailed in **Table 2** using tblastn with--outfmt ‘6 std qlen slen sseq’ to output the standard 12 Blast output columns as well as query length, subject sequence length and aligned subject sequence, and otherwise default parameters. Subsequent filtering was performed to retain only the top hit in each case. To identify putative loss-of-function mutations via truncation or frameshift, we identified cases where the top tblastn hit was shorter than the query protein sequence. These “short alignments” were defined as those where qstart (column 8) > 1 or qend (column 9) < qlen (column 14). The rationale was that short alignments indicate one of three possible scenarios: 1. The alignment is incomplete because part of the gene sequence is missing in the assembly (i.e. the gene is truncated); 2. The alignment is incomplete because the reading frame is disrupted by a frameshift mutation, or 3. The alignment is incomplete due to a contig break. While the first two scenarios indicate loss-of-function, the third is a technical artefact. We therefore excluded cases where the short alignment was positioned at the start or end of a contig, based on the sstart, send, and slen columns (columns 10, 11 and 15). Across the proteins assessed, only 21 alignments were positioned bordering the start or end of a contig. Isolates with short alignments that did not border the start or end of a contig were also matched to their corresponding GPS metadata. To identify putative loss-of-function via nonsense mutations, analysis was restricted to full-length alignments (qstart = 1 and qend = qlen). Within these, the subject sequence (column 16) was used to identify genomes with premature stop codons “*” and the positions that these occurred. Isolates with premature stop codons were matched to their corresponding GPS metadata to identify trends in serotype, clinical manifestation, or isolation site.

**TABLE 2.**
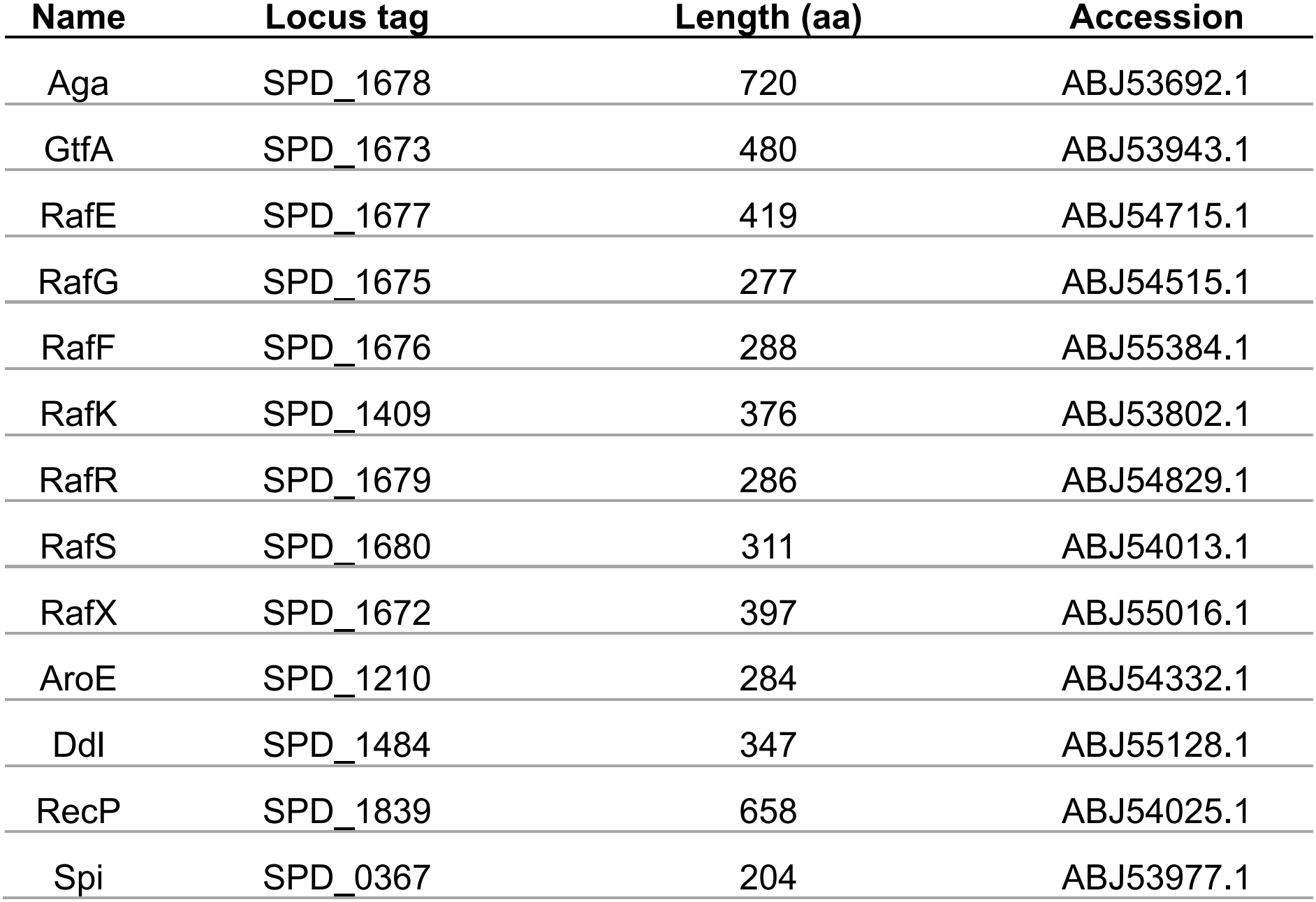
D39 Proteins included in truncation and residue conservation analysis.

| **Name** | **Locus tag** | **Length (aa)** | **Accession** |
|---|---|---|---|
| Aga | SPD_1678 | 720 | ABJ53692.1 |
| GtfA | SPD_1673 | 480 | ABJ53943.1 |
| RafE | SPD_1677 | 419 | ABJ54715.1 |
| RafG | SPD_1675 | 277 | ABJ54515.1 |
| RafF | SPD_1676 | 288 | ABJ55384.1 |
| RafK | SPD_1409 | 376 | ABJ53802.1 |
| RafR | SPD_1679 | 286 | ABJ54829.1 |
| RafS | SPD_1680 | 311 | ABJ54013.1 |
| RafX | SPD_1672 | 397 | ABJ55016.1 |
| AroE | SPD_1210 | 284 | ABJ54332.1 |
| Ddl | SPD_1484 | 347 | ABJ55128.1 |
| RecP | SPD_1839 | 658 | ABJ54025.1 |
| Spi | SPD_0367 | 204 | ABJ53977.1 |

## RESULTS

### Deletion of *gtfA* alters pneumococcal growth when raffinose is the sole carbon source

Multiple components of the RFO utilisation pathway, including RafR and RafK, have previously been associated with pneumococcal virulence (8, 21). To further define the contribution of this metabolic pathway to pneumococcal pathogenesis, we investigated *gtfA*, which encodes a downstream enzyme involved in raffinose catabolism following its uptake by the pneumococcus. We constructed *gtfA* deletion mutants in the *S. pneumoniae* D39 strain (serotype 2, ST595) and the EF3030 strain (serotype 19F ST43) (22, 23). Growth in rich medium, Serum Broth, was comparable between the *S. pneumoniae* D39Δ*gtfA*::Janus and the parental (*rpsL*) strain (**Figure 1A)**. We then examined the growth in CDM supplemented with either 0.5% glucose, 0.5% galactose or 0.5% raffinose. For the D39 strains, growth in glucose (**Figure 1B**) and galactose (**Figure 1C**), representing carbon sources with greater availability in the blood vs upper respiratory tract, respectively, were identical. Growth in raffinose was largely comparable between the strains, but with a minor growth delay and marginal reduction in terminal OD_600_ observed for D39Δ*gtfA*::Janus compared with the parental strain (**Figure 1D**). We next explored the growth of the deletion mutant in the EF3030 background. Growth in Serum Broth was consistent between the wild-type and deletion strains (**Figure 1E).** Similar growth was observed between EF3030 wild-type and *gtfA* deletion strains in glucose **(Figure 1F)** and galactose **(Figure 1G).** In raffinose, deletion of *gtfA* in the EF3030 strain resulted in comparable initial growth rates, but the *gtfA* deletion displayed a lower terminal absorbance during stationary phase relative to wild-type **(Figure 1H).** This change was more pronounced in the EF3030 strain than in the D39 background (**Figure 1H and 1D**).

**Figure 1.**
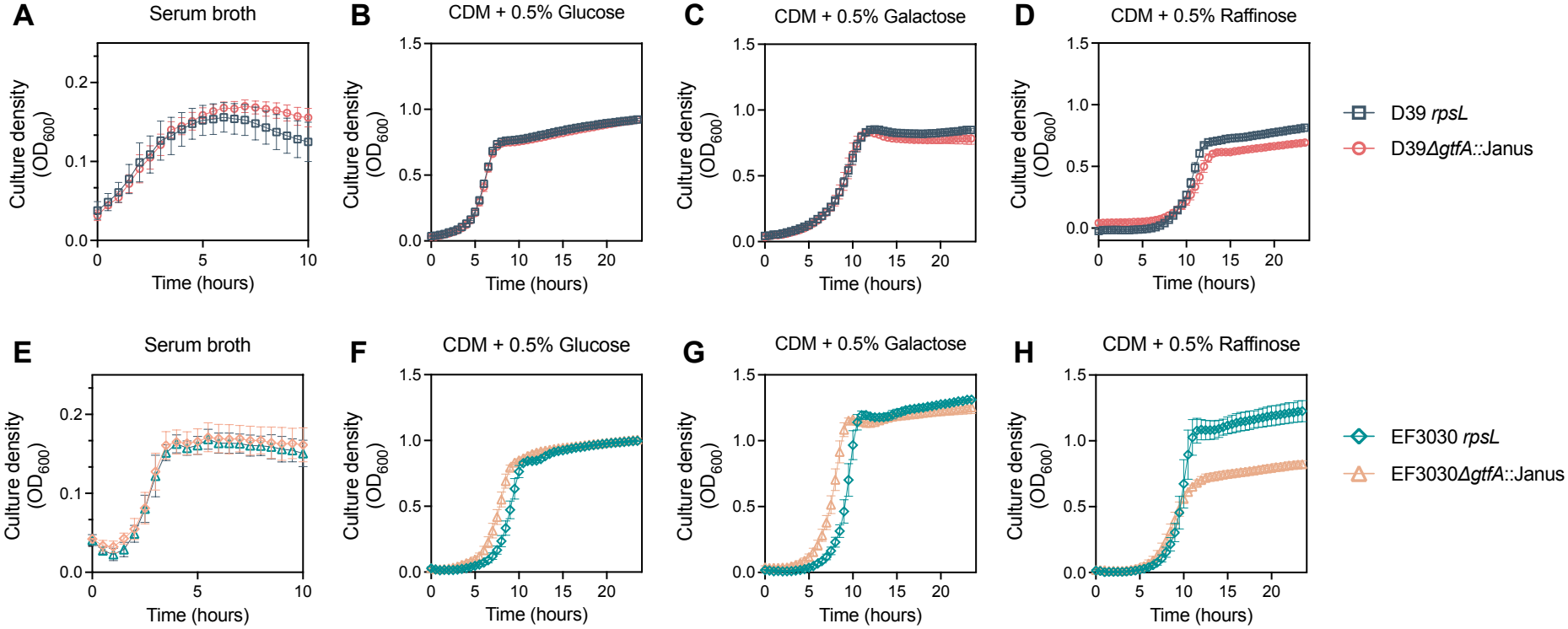
**Growth kinetics of *S. pneumoniae gtfA* knockout strains**. In both D39 and EF3030 strain background, parental (*rpsL*) and mutant strains (Δ*gtfA::Janus*) were cultured in Serum Broth **(A, E).** To assess carbon source utilisation strains were also grown in a chemically defined medium (CDM) that was supplemented with either 0.5% glucose **(B, F),** 0.5% galactose **(C, G)** or 0.5% raffinose **(D, H).** Growth was monitored for either a 10hr (**A, E**) or 24hr **(B, C, D, F, G, H)** period by a SpectroSTAR Omega spectrophotometer with OD600 measurements being taken every 30 minutes over the selected time period. Data presented is the mean OD600 ± standard deviation (SD). Each condition was performed in technical triplicate and assays were completed in biological triplicate (n=3).

### Loss of *gtfA* enhances pneumococcal nasal colonisation in murine models

We next assessed the impact of *gtfA* loss on pathogenesis in a bacteraemic mouse model using strains in the D39 background, which disseminates rapidly to the blood. CD-1 Swiss mice were intranasally challenged with approximately 1 × 10^7^ CFU of either the D39*rpsL* or the D39Δ*gtfA*::Janus strain. The bacterial burden in the blood, lungs, brain, nose and ears was determined 24 hrs post challenge. There was no significant difference in bacterial CFU in the blood, lungs or brain of mice **(Figure 2A)**. However, mice challenged with the D39Δ*gtfA*::Janus strain had significantly higher bacterial numbers in the nose and ears compared with the parental strain **(Figure 2A)**, with a 0.68 log increase in the nose (*P* = 0.0491), and a 1.18 log increase in the ears (*P* = 0.0335). Although differences in middle ear CFU counts were observed for the D39Δ*gtfA*::Janus strain relative to the parental, the possibility that bacteraemic blood contributed to bacterial recovery from the middle ear could not be fully excluded, as blood contamination was at times observed during collection of this sample despite prior PBS perfusion. We therefore examined the phenotype in an alternative infection model using the EF3030 strain that does not induce bacteraemia in mice. CD-1 Swiss mice were intranasally challenged with approximately 7 × 10^7^ CFU of either EF3030*rpsL* or EF3030Δ*gtfA*::Janus. No pneumococci were detected in the blood of mice infected with either strain, and there were no significant differences in bacterial burden in the lungs, brain or ears (**Figure 2B**). However, we note that two of the animals infected with the EF3030Δ*gtfA*::Janus strain displayed substantially higher pneumococcal burden in the ear, exceeding 10^6^ CFU. Consistent with the findings in the D39 background, mice challenged with EF3030Δ*gtfA*::Janus exhibited a significant increase in the number of bacteria in the nose compared with the parental strain (*P* = 0.0210). The increase in bacterial numbers across two strain backgrounds demonstrates an association between *gtfA* disruption and increased bacterial recovery from the nasopharynx at the 24 hr time point. However, these data do not distinguish between enhanced establishment, increased replication, or reduced clearance of bacteria from this site.

**Figure 2.**
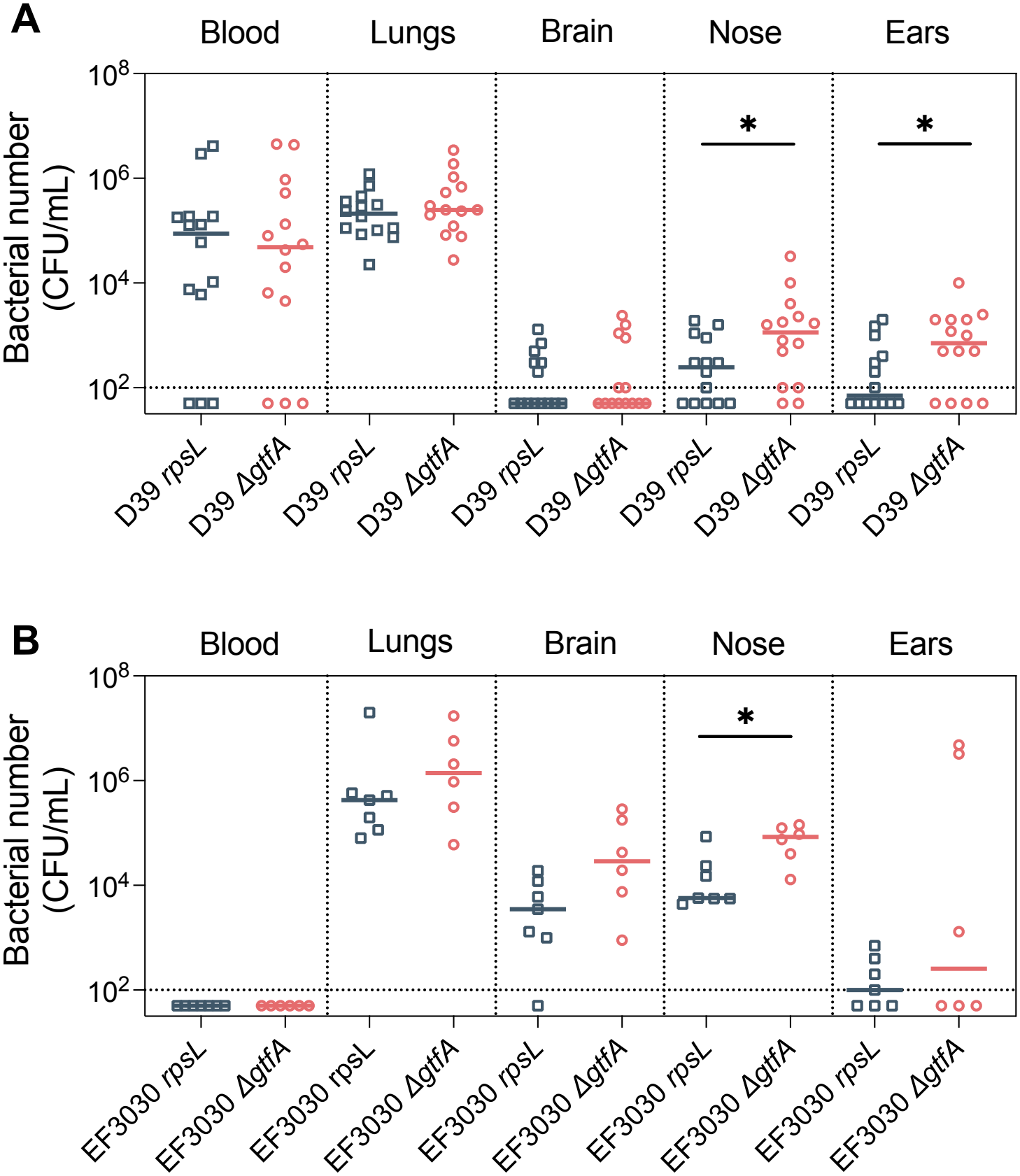
Murine infection profiles of *S. pneumoniae* serotype 2, D39, and serotype 19F, EF3030 strains and their *gtfA* knockouts. For D39 background murine infection phenotype assessment, groups of seven female Swiss mice were intranasally challenged with approximately ∼1×10^7^ CFU bacteria. 24hrs post challenge, pneumococci were enumerated from the blood, lungs, brain, nose and ears of mice (**A**). Data is from two independent experiments. For EF3030 background investigations, groups of six or seven female Swiss mice were intranasally challenged with approximately ∼7×10^7^ CFU bacteria. 24 hrs post challenge, pneumococci were enumerated from the blood, lungs, brain, nose and ears of mice (**B**). Data is from a single experiment. For both **A and B**, faint dotted line indicates the limit of detection (100). Statistical significance was determined by non-parametric Mann-Whitney U test, where *P =* 0.0332 (*).

Strains deficient in *gtfA* display increased adherence to pharyngeal cells and altered pneumococcal cell surface phenotype when in the presence of raffinose We next explored phenotypes that might contribute to the increased nasopharyngeal bacterial burden associated with *gtfA* disruption. Given the known links between carbohydrate metabolism, capsule abundance and epithelial interactions, we assessed capsule-associated exclusion measurements and adherence in the EF3030 background. Capsule-associated exclusion zones were assessed by a modified FitC-Dextran exclusion assay as previously described (18) (**Figure 3A).** Carbon source had a significant effect on apparent capsule-associated exclusion measurements in the parental EF3030*rpsL* strain, with larger capsule-associated exclusion zones observed following growth in CDM + 0.5% Raffinose, compared with 0.5% glucose. In contrast, in apparent exclusion-done dimensions was not observed in the EF3030*ΔgtfA*::Janus strain, which produced similar amounts of capsule when grown in either raffinose or glucose (**Figure 3B**). These observations suggest that disruption of *gtfA* may alter bacterial surface properties and under raffinose-supplemented conditions. Capsule abundance can influence interactions with the nasal epithelium (24, 25). We therefore examined the ability of EF3030*rpsL* and EF3030Δ*gtfA*::Janus to adhere *in vitro* to Detroit 562 nasopharyngeal cells. As both EF3030 strains displayed similar initial logarithmic growth profiles in both glucose and raffinose, we tested the EF3030*rpsL* and EF3030Δ*gtfA*::Janus strains in CDM + 0.5% glucose or raffinose. For the EF3030*rpsL* strain, a significantly lower number of adherent cells were observed when cultured in raffinose, compared with glucose. This disparity was not replicated in the EF3030Δ*gtfA*::Janus strain, with no significant difference in the total number of adherent cells being observed (**Figure 3C**). Adherence differed between the parental and *gtfA* mutant strains only under raffinose supplemented conditions. While these finding are compatible with an interaction between carbohydrate metabolism and bacterial surface properties, the specific underlying mechanisms remain undefined.

**Figure 3.**
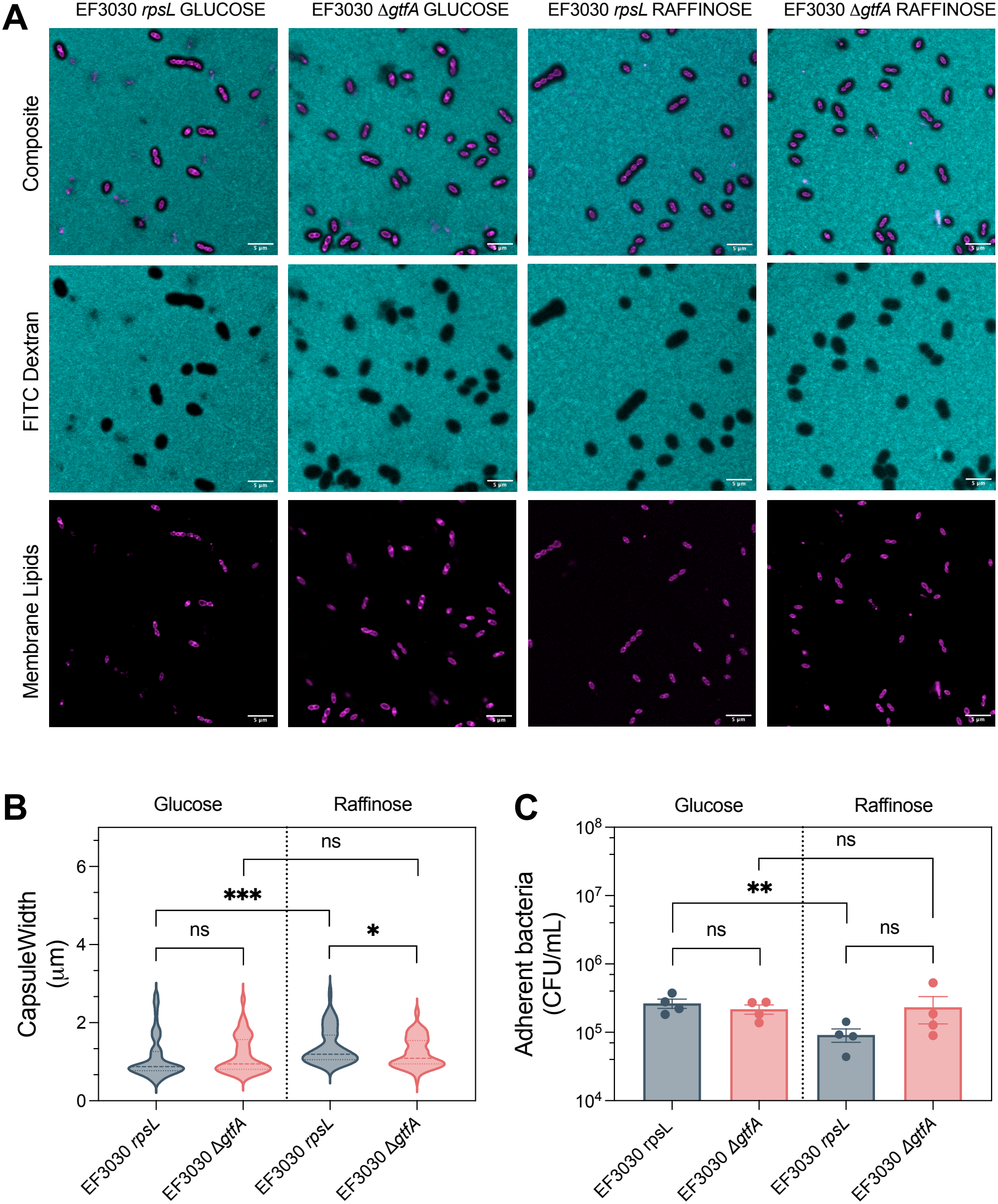
*S. pneumoniae* EF3030 and *ΔgtfA* strain pharyngeal adherence and relative capsule production. Capsule thickness of the EF3030 strains when cultured in either glucose or raffinose was measured by a modified dextran exclusion assay (18)**(A, B)**. Slides were imaged on a Zeiss LSM980 Confocal microscope using a 60x objective. Approximately 80 cells were measured using the Fiji macro plugin, programmed by Eichner et. al 2025 (18) for each strain and condition. A representative of the imaging results is presented in panel **(A)**. Data is representative of a single biological replicate. Statistical analysis was performed using two-tailed Student’s t-test, where *P* values of <0.05 were deemed statistically significant. \*\**P* < 0.0021. Detroit 562 human nasopharyngeal carcinoma cells were used to determine adherence capacities of EF3030 *rpsL* and EF3030Δ*gtfA::janus* strains **(C)**. Bacteria were cultured in CDM with 0.5% Glucose or 0.5% Raffinose in 37 °C with 5% CO2 for ∼3.5hours (mid-log). Cultures were then resuspended in CDM with the respective carbon sources, to an OD600 of 0.2 before being added to Detroit cell monolayers. Plates were incubated for 2hrs before being tested for adherent bacteria by CFU counts. Assays were performed in at least technical duplicate, and biological triplicate. Statistical analysis was performed using two-tailed Student’s t-test, where *P* values of <0.05 were deemed statistically significant. \**P* < 0.0332, \*\*\**P* < 0.0002.

### Nonsense mutations are relatively overrepresented in *gtfA* and were primarily identified in serotype 3 ST180 strains

Variation within genes of the RFO utilisation pathway has previously been described in a small number of clinical isolates (7, 8). However, the global prevalence of loss-of-function variants in the genes encoding this pathway remains largely unexplored. With the putative nasal colonisation benefit of loss of GtfA described above, we interrogated the Global Pneumococcal Sequencing (GPS) project database (19) to identify how frequent predicted loss-of-function mutations in the RFO utilisation pathway are. The GPS database consisted of 20,824 pneumococcal whole-genome sequences available at the time of analysis (**Supplementary Figure 1**) collected between 1989 and 2018 (**Supplementary Figure 2**).

As the functional consequences of amino acid substitutions cannot be reliably inferred without experimental validation, we focused our analysis here on the presence of premature stop codons in full length alignments or truncations and frameshifts that confer shortened alignment lengths. To account for sequence errors in genome assemblies, a number of housekeeping proteins were included as negative controls as these were not expected to contain frequent loss-of-function mutations. These, along with D39 reference sequences for the RFO utilisation pathway proteins included in the analysis are presented in **Table 2**.

The number of full-length alignments with premature stop codons are presented in **Figure 4A**. GtfA harboured the greatest number of predicted truncations via nonsense mutation, with premature stop codons identified in 248 sequences for this 1,443-bp gene (**Figure 4A; Supplementary Table 1**). In comparison, fewer premature stop codons were detected in related genes within the same pathway, including *rafE* (56 sequences; 1260 bp), *aga* (34 sequences; 2163 bp), *rafG* (23 sequences; 834 bp), *rafF* (25 sequences; 867 bp), *rafK* (7 sequences; 1131 bp), and *rafR* (18 sequences; 861 bp). Housekeeping genes each had only 0 or 1 isolate with a nonsense mutation, indicating the reliability of the method and suggesting that the increased frequency of truncations in *gtfA* was not associated with gene length. A large proportion of genomes with *gtfA* premature stop codons (123/248) corresponded to serotype 3 strains, however *gtfA* premature stop codons were also identified in serotypes 6B (33/248) and 6A (27/248) (**Figure 4A)**.

**Figure 4.**
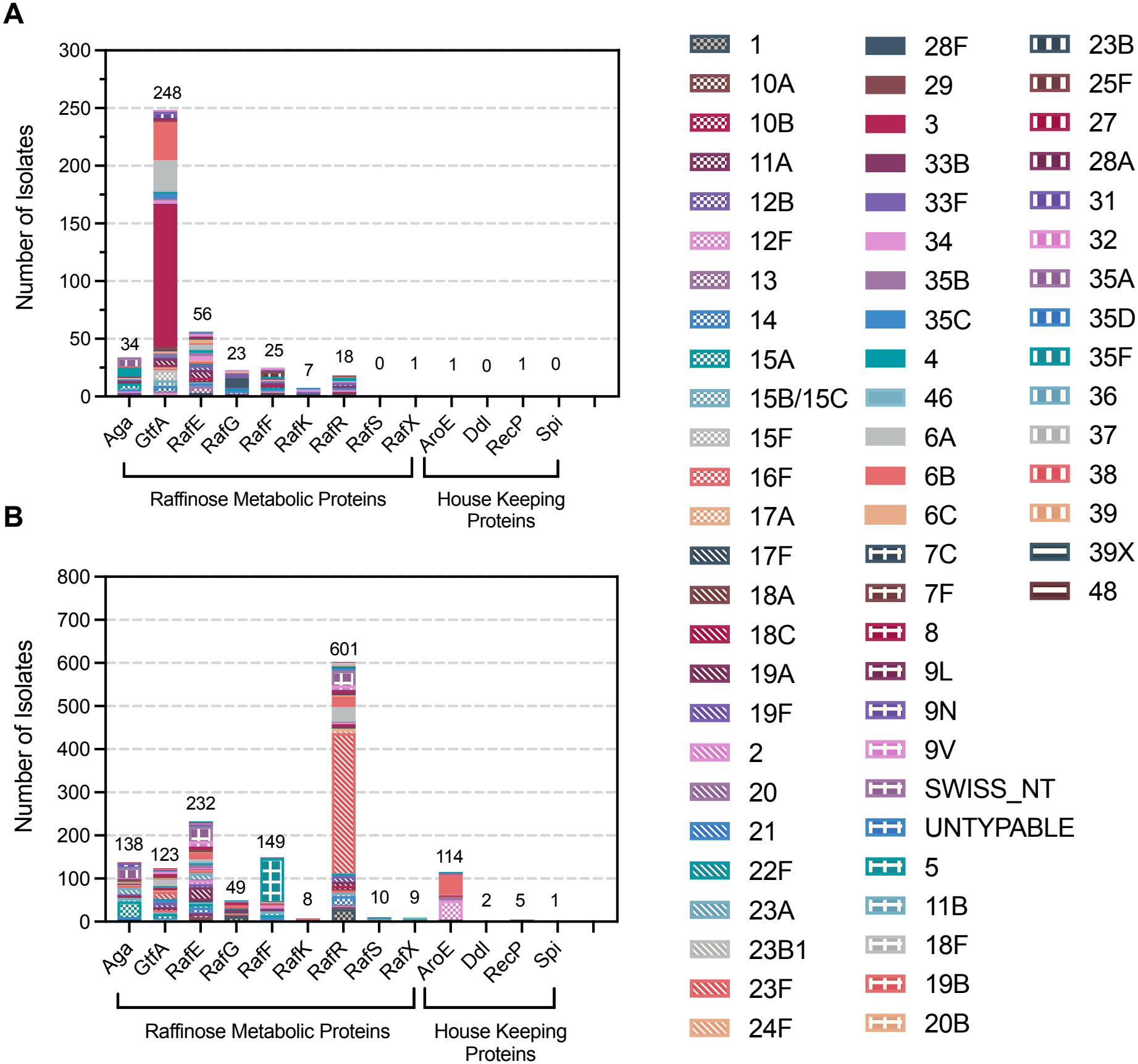
Putative loss-of-function truncations are most frequent in GtfA and RafR compared to other raffinose metabolic pathway proteins. A snapshot of the Global Pneumococcal Sequencing (GPS) project database (19) containing 20,824 pneumococcal whole genome sequences was used for the analysis. Nonsense mutations appeared overrepresented in *gtfA* compared to other RFO pathway genes (**A**). For **A**, the snapshot was first refined to only isolates with full-length alignments. Truncations and/or frameshifts appeared most frequently in RafR (**B**). For **B**, the snapshot was refined to only isolates with non-full-length alignments that did not border a contig break. The numbers above each bar represent the number of isolates with a premature stop in their respective full length protein sequence. Database sequences and metadata acquisition date was 21/06/2024. For both **A** and **B** housekeeping proteins were used as a control as these were not expected to contain frequent loss-of-function mutations. See **Table 1** for locus tags, protein lengths and accession numbers for the proteins included in the analysis.

Of the 248 isolates with premature stop codons in *gtfA*, 122 contained stop codons at position 118/480 (**Figure 5A**). Of these, 117/122 were serotype 3, a poorly controlled serotype worldwide (26), and the majority (91/117) were sequence type 180 (**Figure 5B)**, currently the major clone of serotype 3 (27). The residue 118 truncations were not the result of a single sample collection point, with isolates originating from geographically distinct sites (**Figure 5D**) and over a large period of time spanning from 1995-2018 (**Figure 5E**). While the majority appear to have been isolated from patients diagnosed with Invasive Pneumococcal Disease (IPD) (**Figure 5C**), IPD isolates were overrepresented within this database (11,822/20,824, 56.8%), compared to carriage isolates (7,908/20,824, 38%) (**Supplementary Figure 1A**). In contrast, analysis of the next most abundant truncation site (67/480) with 45 sequences, revealed an increased representation of serotype 6A and carriage isolates, predominantly originating from Africa, a pattern that might reflect the expansion of a specific circulating clone. However, the majority of these were isolated in the same year, 2009, and therefore may represent a specific collection or sampling event **(Supplementary Figure 3).**

**Figure 5.**
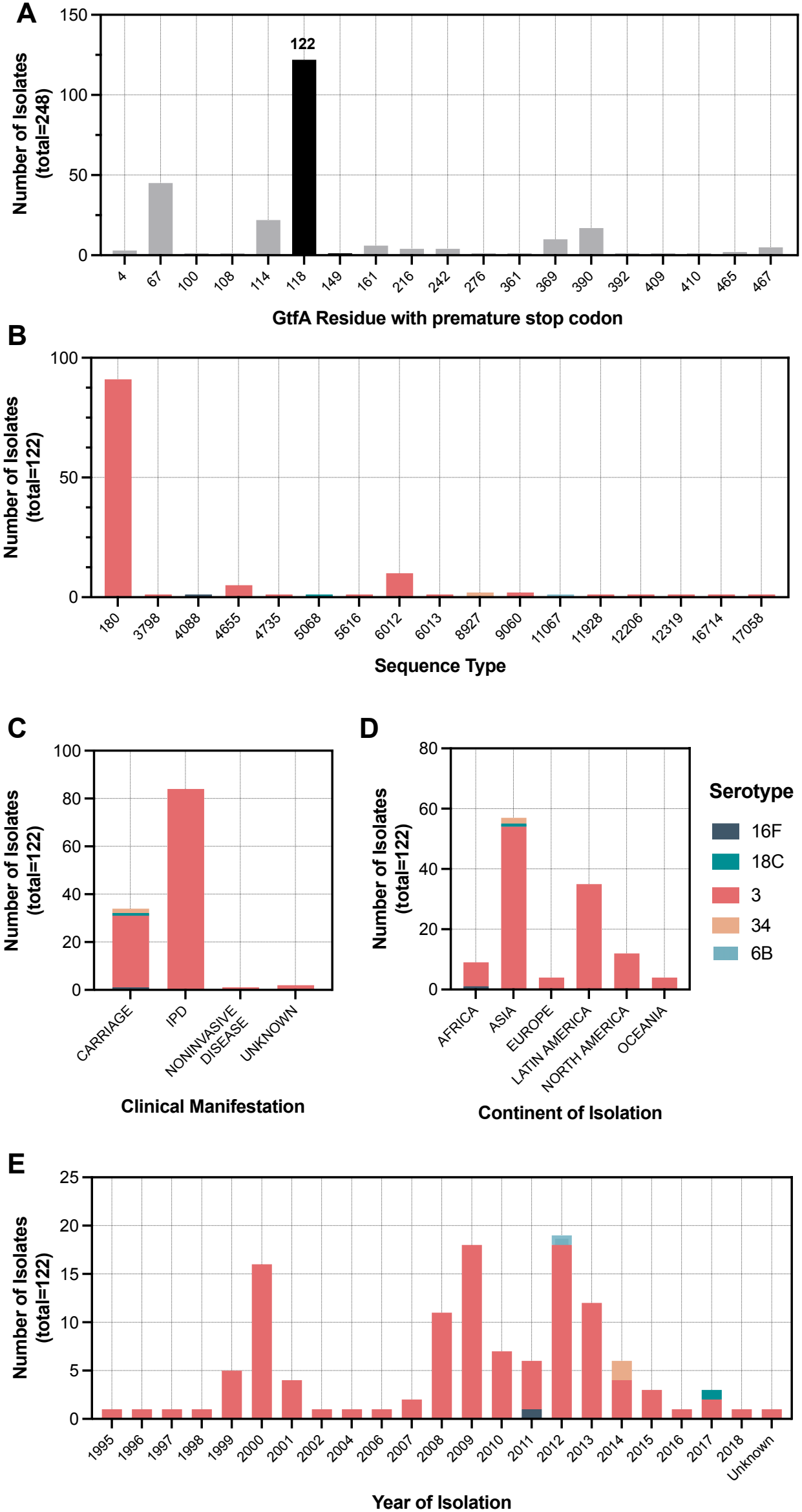
Putative GtfA loss-of-function truncations via missense mutation appear primarily in a dominant Serotype 3, ST180 clone. For isolates with premature stops in their full length GtfA alignments generated in Figure 4A was used. The number of isolates with premature stops identified at each residue of GtfA are presented in (A). The black shaded bar in (A) illustrates the most abundant position for a premature stop in GtfA to occur, residue 118. (B) shows the *in silico* sequence type (ST) of the 122 isolates with premature stops at GtfA residue position 118, (C) depicts the clinical manifestation of the patients these isolates were collected from, (D) shows the continent they were isolated from and (E) illustrates the year that they were collected. The colours in plots B-D represent the serotype of each of the isolates, with serotype 3 (red) making up the majority of isolates with premature stops at residue 118.

### Frameshifts and/or truncations are overrepresented in RafR and largely occur in serotype 23F strains

We next assessed the number of isolates with putative loss-of-function of RFO utilisation pathway proteins via truncation and/or frameshift (**Figure 4B**). These were identified by “short alignments” that did not span the full length of the query protein (see Methods). Interestingly, *rafR* had the highest frequency of short alignments, with putative loss-of-function via frameshift or truncation in 601 sequences (**Figure 4B).** Fewer short alignments were identified in the other genes, including *rafE* (232 sequences), *rafF* (149 sequences), *aga* (138 sequences), *gtfA* (123 sequences), *rafG* (49 sequences), *rafS* (10 sequences), *rafX* (9 sequences) and *rafK* (8 sequences). Most housekeeping proteins had ≤5 non-full-length alignments, with the exception of AroE (n=114; **Figure 4B**). Further analyses revealed that 112/114 of the non-full-length alignments for AroE were >98% of the length of the query protein (**Supplementary Figure 4)**, indicating possible alignment artefacts rather than genuine loss-of-function. While similar artefacts may also have inflated the number of short alignments for some RFO utilisation pathway proteins, the impact for RafR is likely negligible (median alignment length 58%; Supplementary Figure 4).

Given the abundance of non-full-length alignments identified for RafR, these were probed further in **Supplementary Figure 5**. The most frequently observed non-full-length alignment for the 286 residue RafR protein spanned from residue 1 to 166 (n=494) and is highlighted in black in **Supplementary Figure 5A.** This 166-residue form occurs primarily in serotype 23F strains (n=324), including those belonging to ST2059 (n=78), ST242 (n=68) and ST6279 (n=97) (**Supplementary Figure 5B)**. Strains carrying this form were relatively evenly distributed between carriage (n=233) and IPD (n=243) patients, and 77.9% (n=385) out of the 494 isolates originated from Africa (**Supplementary Figure 5C and D)**. Additionally, the majority of the 166-residue RafR form were collected over a period of approximately 10 years from 2005-2015, representing isolation times across a wide distribution of years (**Supplementary Figure 5E).**

## DISCUSSION

The ability of *S. pneumoniae* to adapt its metabolic profile to the distinct nutrient availability of host niches is recognised as an important element of pneumococcal colonisation and disease (5, 28–30). In particular, a link between components of the RFO utilisation system and differences in bacterial burden at distinct host sites in mice has previously been established, including for both RafK, a component of the uptake protein, and RafR, the regulator of the system (8). Our current findings extend this model with evidence that variation in the downstream sucrose phosphorylase, GtfA, may also influence pneumococcal behaviour in the upper respiratory tract. Using the well-characterised invasive and non-invasive pneumococcal strains D39 and EF3030, respectively, we demonstrate that loss of GtfA is associated with increased bacterial burdens in the nose of mice. We identified a relatively increased abundance of truncation by nonsense mutation in GtfA across a global pneumococcal genome collection. These truncations were most abundant within serotype 3, 6B and 6A, and were not confined to specific lineages, although phylogenetic analyses were not performed and therefore the evolutionary origins of these variants remain uncertain. These observations demonstrate an association between *gtfA* disruption and increased nasopharyngeal bacterial burden in mice. However, the mechanisms responsible remain unclear.

Once internalised by the pneumococcus, raffinose is degalactosylated by the alpha-galactosidase enzyme, Aga, to produce sucrose (12). GtfA can then utilise this sucrose as a substrate to produce fructose and α-D-glucose-1-phosphate (α-Glc1P). The fructose, after phosphorylation by a fructokinase such as ScrK (5), feeds into glycolysis. The α-Glc1P, also generated by GtfA, can then be interconverted to Glc6P by a phosphoglucomutase (*pgm)* and Glc6P can enter glycolysis or peptidoglycan synthesis. However, α-Glc1P is also an important intermediate for capsule biosynthesis (31). We therefore hypothesised that this loss of GtfA may reduce the availability of sugar precursors required for capsular polysaccharide biosynthesis under conditions in which RFOs are utilised. Consistent with this hypothesis, the capsule-associated exclusion measurements in the EF3030 background suggest that *gtfA* disruption may influence pneumococcal surface properties under raffinose-supplemented conditions. However, the dextran approach used in the current study measures the exclusion zone surrounding bacterial cells and does not directly quantify capsular polysaccharide abundance. Although the observed difference in nasopharyngeal cell adherence is compatible with altered capsule-associated properties a causal relationship between these two phenotypes is yet to be established. Consequently, the possibility that altered carbohydrate metabolism influences capsule biosynthesis and subsequent host-cell interactions remains a hypothesis. Direct measurements of capsular polysaccharide abundance using quantitative approaches such as serotype-specific antibody staining and flow cytometry would be required to address this question. Collectively, these observations are consistent with the hypothesis that disruption of *gtfA* may alter carbon flux during utilisation of RFOs, which could influence capsule-associated surface properties and epithelial adherence. However, future studies performing direct measurements of metabolic flux, intracellular metabolite concentrations or capsule biosynthesis would provide important information to address this hypothesis.

Deletion of *gtfA* may alternatively drive flux through the sucrose metabolic pathway, components of which have been linked to both murine infection and colonisation (5). Internalised sucrose or the uptake of external sucrose-6P via a Phosphotransferase System (PTS), ScrA, can be further metabolised by Sucrose-6-phosphate Hydrolase (*scrB*, previously *scrH*) to generate D-fructose and D-glucose, which can ultimately feed into glycolysis. A prior study demonstrated that *scrB* (*scrH*) contributed to murine colonisation, with competitive index studies suggesting loss of this protein attenuates fitness in both the nasopharynx and lung (5). Interestingly, these observations may be largely consistent with our mouse model findings. While not assessed in the present study, deletion of *gtfA* may reduce production of α-Glc1P, limiting the availability of precursors for capsule biosynthesis and enhancing interactions with the nasal epithelium that favour colonisation of this site, a proposed model depicted in **Figure 6**. While further studies are required to assess any potential metabolic changes, the increased flux through glycolysis at the expense of the production of capsule intermediates may provide a possible explanation for the opposing colonisation phenotypes observed relative to the parental wild-type strains for the *gtfA* in this study compared with the *scrB* mutants of the earlier study (5).

**Figure 6.**
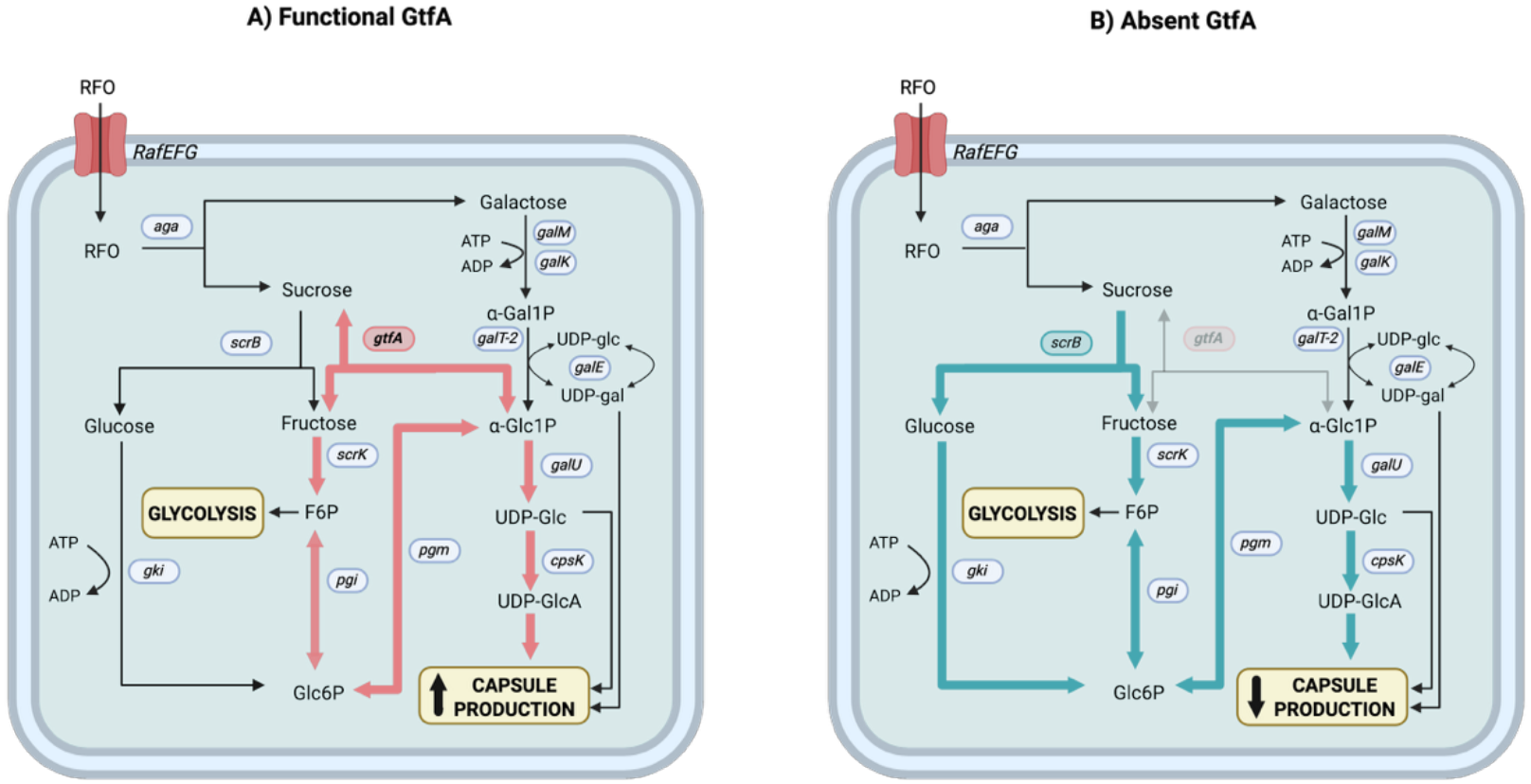
Proposed model for the impact of GtfA loss on pneumococcal metabolic and capsule biosynthesis pathways. The metabolic pathway when an RFO is imported into the pneumococcus is depicted in (**A**), with pathways constructed based on information from KEGG (36) and partially adapted from (37). Red arrows depict the theoretical flow of metabolites towards capsule production when GtfA is functional. The proposed metabolic pathway when an RFO is imported into the pneumococcus and GtfA is absent and/or non-functional is presented in (**B**). Blue arrows depict the likely flow of metabolites towards capsule production when GtfA is non-functional and therefore the conversion of sucrose directly to α-Glc1P is suspected to be absent, which we hypothesis would reduce the flux of metabolites required for capsule production. Metabolic steps are depicted with associated genes (light blue boxes) encoding proteins with a putative or characterised role in metabolite production. *RafEFG* (raffinose-family oligosaccharide uptake ABC transporter), *manLMN* (monosaccharide uptake phosphotransferase transporter), *aga* (α-galactosidase), *gtfA* (sucrose phosphorylase), *scrB* (sucrose-6-phosphate hydrolase), *scrK* (fructokinase), *pgi* (glucose-6-phosphate isomerase), *gki* (glucose kinase), *pgm* (phosphoglucomutase), *galM* (galactose mutarotase), *galK* (galactokinase), *galT-2* (galactose-1-phosphate uridyltransferase), *galE* (UDP-Glc epimerase), *galU* (UTP-glucose-1-phosphate uridyltransferase), *cpsK* (UDP-glucose 6-dehydrogenase), ATP (adenosine triphosphate), ADP (adenosine diphosphate), α-Gal1P (alpha-galactose-1-phosphate), UDP-glc (uridine diphosphate glucose), UDP-glcA (uridine diphosphate glucuronic acid), UDP-gal (uridine diphosphate galactose), α-Glc1P (α-D-glucose-1-phosphate), F6P (fructose-6-phosphate), Glc6P (glucose-6-phosphate).

An earlier study, primarily exploring the regulation of alpha-galactosidase (*aga*) within the RFO utilisation system, identified that inactivation of GtfA had no effect on raffinose metabolism (11). Our growth findings are consistent with these observations, as *gtfA* mutants retained the ability to grow when raffinose was the sole carbon source. However, deletion of *gtfA* reduced stationary phase cell density in the EF3030 background, with a smaller but reproducible effect also observed in D39. The mechanism underlying this phenotype remains unresolved. Potential explanations could include altered carbon flux, changes in fermentation end products or broader physiological adaptations, although further metabolomic, transcriptomic or proteomic analyses would be required to directly evaluate these possibilities. Measurements of metabolic flux, culture pH, and fermentation end products, including lactate, may aid in defining the mechanism that underlies the observed phenotype and its apparent strain dependence. This previous study also reported that deletion of *gtfA* did not have a polar effect on the expression of the remainder of this operon (*tacL*) (11). While the potential polar impacts of the *gtfA* deletion strains described here were not directly evaluated, previous studies assessing the impact of deletion of the downstream gene *rafX* (now annotated as *tacL*) demonstrated that this markedly impaired pneumococcal adherence to human lung epithelial cells (32), murine lung epithelial cells and human endothelial cells (33). In contrast, we observed no difference in adherence between *gtfA* knockout and parental EF3030 strains when prepared in CDM + 0.5% glucose, suggesting that our phenotypic findings are unlikely due to polar impacts on *tacL*.

An important limitation of the present study is the absence of genetic complementation to confirm that the observed phenotypes are directly attributable to disruption of *gtfA*. It is possible that the pneumococcal transformation process favours the selection of variants with reduced capsule expression, which could influence host-cell interactions independently of the *gtfA* disruption. The increased nasopharyngeal bacterial burden observed in both the D39 and EF3030 deletion backgrounds supports a consistent association with *gtfA* disruption and the capsule-associated phenotype was carbohydrate dependent, suggesting the likelihood of this is low. However, further validation of the phenotypes using genetically complemented strains and a wider panel of pneumococcal strains would further strengthen these findings. In addition to these limitations, the increased bacterial recovery from ears in the D39 strain should be interpreted cautiously, as despite perfusion, dissemination via bacteraemia and potential blood contamination during sampling from this site could not be fully excluded. The absence of a statistically significant ear phenotype in the non-bacteraemic EF3030 model further limits the conclusions drawn regarding a specific middle-ear effect. However, further analyses, ideally in robust models that can better model the kinetics of middle ear infection would aid in defining a potential impact in this site.

Capsular polysaccharide is a major virulence factor that protects the pneumococcus against complement deposition and phagocytic clearance (24, 25, 34). Sustained reductions in capsule production would therefore be expected to compromise survival during invasive disease. However, following dissemination into glucose-rich host niches such as the bloodstream, *ccpA* repression (35) would circumvent any GtfA-mediated differences in capsule production, promoting wild-type levels of capsule and maintenance of immune evasion. Our data support this, as the *gtfA* deletion mutant strain displayed comparable blood and lung bacterial burdens to the wild-type parental strain. In addition, as GtfA truncations were observed in many isolates from IPD patients, we propose a niche-specific model in which GtfA-deficient or attenuated strains may exhibit reduced capsule production only when reliant on RFO metabolism, which is most likely experienced within the nasopharynx of the host. Under these conditions, reduced capsule may promote adherence, thereby increasing colonisation potential without compromising overall fitness in other host sites. It is important to note that while we demonstrate potential impacts on capsule, the resulting downstream changes, such as the upregulation of proteins associated with adherence or nasopharyngeal interactions have not been directly studied. Further analyses of the transcriptomic changes between the wild-type and *gtfA* deletion strains may uncover pathways up- or down-regulated, which may also contribute to the infection phenotypes observed.

An interesting observation of the current study was the abundance of isolates with truncated *rafR* alignments, compared to the other genes in the RFO pathway. RafR is a transcriptional activator of the raffinose-utilisation pathway, regulating *rafE*, *rafF*, *rafG*, *gtfA*, *rafK* and *aga* (8, 11). Loss of RafR function and subsequent reduction in RFO utilisation, may reflect the phenotype of strains deficient in GtfA observed in the current study. However, functional characterisation of truncated RafR would be necessary to determine whether these forms retain regulatory activity and whether their prevalence reflects repeated loss-of-function or inheritance within successful lineages.

Another limitation is that the expression of the RFO utilisation system, and thus *gtfA*, relies on the presence of an RFO, such as raffinose (11). While our *in vitro* studies allowed precise control of carbohydrate availability, the host presents a far more complex nutritional environment, with both the composition and abundance of carbohydrates differing greatly between host niches. Raffinose is a plant-based sugar found in many vegetables and whilst there is evidence that this carbohydrate can be absorbed in the intestine (36), there are limited studies exploring the abundance of this carbon source in the nasopharynx of human or murine hosts. Our earlier study of different pneumococcal strains reported expression of *aga, rafG* and *rafK* genes in RNA from pneumococci from mouse lung tissue following intranasal pneumococcal challenge, while no expression was observed when pneumococci are grown *in vitro* in the absence of raffinose (8). This suggests that pneumococci are exposed to a nutritional composition in the host environment that triggers activation of this pathway. RafEFG is predicted to be capable of importing similar trisaccharides and RafK has previously been associated with the uptake of sialic acid and maltotetraose (8, 12, 37). Consequently, raffinose may not represent the physiological substrate regulating this pathway *in vivo,* and instead be conferred by a yet-to-be identified related oligosaccharide found at relevant concentrations in the nasopharynx of the host. Further analyses detailing the available host carbohydrates, particularly those that can be effectively liberated by the pneumococcus, or by other commensal bacterial species also colonising the nasopharynx, would provide greater insight into the relationship of the RFO utilisation system and the observed tissue tropisms of the current study. Additionally, the murine phenotype observed in the current study may not fully reflect the role of *gtfA* during human colonisation, transmission or competition within the human nasopharynx. As such, the greater bacterial burden in mice may not necessarily indicate that *gtfA* confers a universal fitness advantage in natural human carriage.

Collectively, our findings have identified a potential association between disruption of *gtfA* and increased murine nasopharyngeal bacterial burden in two pneumococcal strain backgrounds. Further observations in the EF3030 strain suggest that disruption of this pathway may influence capsule-associated surface properties and pharyngeal cell adherence under defined carbohydrate conditions. Analysis of a global pneumococcal genome collection further identified naturally occurring predicted loss-of-function variants in *gtfA*, although their functional and evolutionary significance remains uncertain. These findings provide a basis for further investigation of the relationship between raffinose metabolic capacity, pneumococcal surface properties and adaptation to the nasopharyngeal environment.

## ACKNOWLEDGEMENTS

1. E. B. B. was funded by a Fellowship from the Passe and Williams Memorial Foundation, Australia (application ID 11399). K. P. W. was supported by an Australian Government Research Training Program. We acknowledge the use of facilities, scientific and technical assistance of Adelaide Microscopy at Adelaide University, a Microscopy Australia (ROR: 042mm0k03) facility enabled by NCRIS, and acknowledge Mary Jones and Dr Kirk Jensen for assistance with the microscopy analyses.

## AUTHOR CONTRIBUTIONS

Conceptualisation: E.B.B., K. P. W; Methodology: K.P.W., E.B.B., A.E.S.; Formal analysis: K.P.W., E.B.B., A.E.S.; Investigation: K.P.W., E.B.B., K.T.M.; Data curation: K.P.W., E.B.B.; Writing – original draft: K.P.W.; Writing – review & editing: K.P.W., E.B.B. A.E.S., J.P., K.T.M; Supervision: E.B.B., A.E.S; Project administration: E.B.B.; All authors reviewed and approved the manuscript.

## SUPPLEMENTARY TABLES

**SUPPLEMENTARY TABLE 1.**
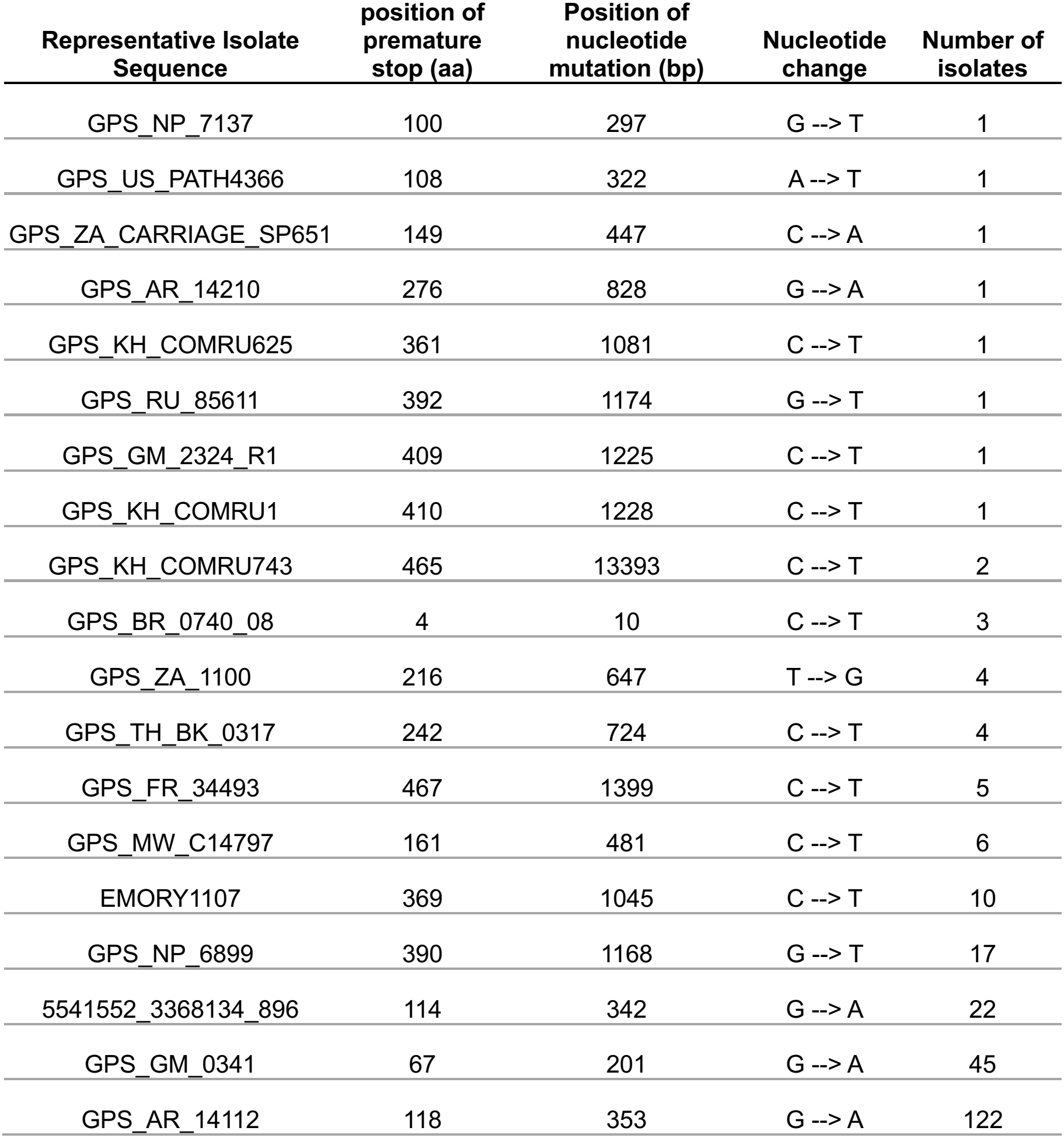
Nucleotide mutations attributed to GtfA premature stop codons. Twenty unique premature stop codon positions were identified across the GtfA cohort (n=248) and a representative of each, along with the nucleotide mutation generating the stop codon is detailed below.

## References

1. Loughran AJ, Orihuela CJ, Tuomanen EI, Portnoy DA, Novick RP, Rood JI, Fischetti VA, Ferretti JJ, Braunstein M. 2019. Streptococcus pneumoniae: Invasion and Inflammation. Microbiology spectrum 7.

2. Melegaro A, Gay NJ, Medley GF. 2004. Estimating the transmission parameters of pneumococcal carriage in households. Epidemiology and infection 132:433–441.

3. Wyllie AL, Rümke LW, Arp K, Bosch AATM, Bruin JP, Rots NY, Wijmenga-Monsuur AJ, Sanders EAM, Trzciński K. 2016. Molecular surveillance on Streptococcus pneumoniae carriage in non-elderly adults; little evidence for pneumococcal circulation independent from the reservoir in children. Scientific reports 6:34888.

4. van der Poll T, Opal SM. 2009. Pathogenesis, treatment, and prevention of pneumococcal pneumonia. The Lancet (British edition) 374:1543–1556.

5. Iyer R, Camilli A. 2007. Sucrose metabolism contributes to in vivo fitness of Streptococcus pneumoniae. Molecular Microbiology 66:1–13.

6. Paixão L, Oliveira J, Veríssimo A, Vinga S, Lourenço EC, Ventura MR, Kjos M, Veening J-W, Fernandes VE, Andrew PW, Yesilkaya H, Neves AR. 2015. Host glycan sugar-specific pathways in Streptococcus pneumoniae: galactose as a key sugar in colonisation and infection [corrected]. PloS one 10:e0121042–e0121042.

7. Agnew HN, Brazel EB, Tikhomirova A, van der Linden M, McLean KT, Paton JC, Trappetti C. 2022. Streptococcus pneumoniae Strains Isolated From a Single Pediatric Patient Display Distinct Phenotypes. Frontiers in cellular and infection microbiology 12:866259.

8. Minhas V, Harvey RM, McAllister LJ, Seemann T, Syme AE, Baines SL, Paton JC, Trappetti C. 2019. Capacity To Utilize Raffinose Dictates Pneumococcal Disease Phenotype. mBio 10.

9. Bidossi A, Mulas L, Decorosi F, Colomba L, Ricci S, Pozzi G, Deutscher J, Viti C, Oggioni MR. 2012. A functional genomics approach to establish the complement of carbohydrate transporters in Streptococcus pneumoniae. PloS one 7:e33320–e33320.

10. Mitchell TJ, Paterson NG, Riboldi-Tunnicliffe A, Isaacs NW. 2006. Purification, crystallization and preliminary X-ray diffraction analysis of RafE, a sugar-binding lipoprotein from Streptococcus pneumoniae. Acta crystallographica Section F, Structural biology and crystallization communications 62:676–679.

11. Rosenow C, Maniar M, Trias J. 1999. Regulation of the α-Galactosidase Activity in Streptococcus pneumoniae: Characterization of the Raffinose Utilization System. Genome research 9:1189–1197.

12. Hobbs JK, Meier EPW, Pluvinage B, Mey MA, Boraston AB. 2019. Molecular analysis of an enigmatic Streptococcus pneumoniae virulence factor: The raffinose-family oligosaccharide utilization system. The Journal of biological chemistry 294:17197–17208.

13. Whyte KP, van der Linden M, Paton JC, Trappetti C, Sheppard AE, Brazel EB. 2026. Loss of RafE impairs raffinose utilization and increases early pneumococcal burden in mice. J Bacteriol 208:e0033026.

14. Sung CK, Li H, Claverys JP, Morrison DA. 2001. An rpsL Cassette, Janus, for Gene Replacement through Negative Selection in Streptococcus pneumoniae. Applied and Environmental Microbiology 67:5190–5196.

15. McLean KT, Tikhomirova A, Brazel EB, Legendre S, Haasbroek G, Minhas V, Paton JC, Trappetti C, Stock AM. 2020. Site-Specific Mutations of GalR Affect Galactose Metabolism in Streptococcus pneumoniae. Journal of bacteriology 203:1.

16. Eijkelkamp BA, Morey JR, Neville SL, Tan A, Pederick VG, Cole N, Singh PP, Ong C-LY, Gonzalez de Vega R, Clases D, Cunningham BA, Hughes CE, Comerford I, Brazel EB, Whittall JJ, Plumptre CD, McColl SR, Paton JC, McEwan AG, Doble PA, McDevitt CA. 2019. Dietary zinc and the control of Streptococcus pneumoniae infection. PLoS pathogens 15:e1007957.

17. Trappetti C, Ogunniyi AD, Oggioni MR, Paton JC. 2011. Extracellular matrix formation enhances the ability of Streptococcus pneumoniae to cause invasive disease. PloS one 6:e19844–e19844.

18. Eichner H, Wu C, Cammer M, Tran ENH, Hirst TR, Paton JC, Weiser JN, Khursigara CM. 2025. Intra-serotype variation of Streptococcus pneumoniae capsule and its quantification. Microbiology spectrum 13:e0308724.

19. Gladstone RA, Lo SW, Lees JA, Croucher NJ, van Tonder AJ, Corander J, Page AJ, Marttinen P, Bentley LJ, Ochoa TJ, Ho PL, du Plessis M, Cornick JE, Kwambana-Adams B, Benisty R, Nzenze SA, Madhi SA, Hawkins PA, Everett DB, Antonio M, Dagan R, Klugman KP, von Gottberg A, McGee L, Breiman RF, Bentley SD. 2019. International genomic definition of pneumococcal lineages, to contextualise disease, antibiotic resistance and vaccine impact. EBioMedicine 43:338–346.

20. Altschul SF, Gish W, Miller W, Myers EW, Lipman DJ. 1990. Basic local alignment search tool. Journal of molecular biology 215:403–410.

21. Minhas V, Aprianto R, McAllister LJ, Wang H, David SC, McLean KT, Comerford I, McColl SR, Paton JC, Veening J-W, Trappetti C. 2020. In vivo dual RNA-seq reveals that neutrophil recruitment underlies differential tissue tropism of Streptococcus pneumoniae. Communications biology 3:293.

22. van Ginkel FW, McGhee JR, Watt JM, Campos-Torres A, Parish LA, Briles DE. 2003. Pneumococcal Carriage Results in Ganglioside-Mediated Olfactory Tissue Infection. Proceedings of the National Academy of Sciences – PNAS 100:14363–14367.

23. Briles DE, Crain MJ, Gray BM, Forman C, Yother J. 1992. Strong association between capsular type and virulence for mice among human isolates of Streptococcus pneumoniae. Infection and Immunity 60:111–116.

24. Hammerschmidt S, Wolff S, Hocke A, Rosseau S, Můller E, Rohde M. 2005. Illustration of Pneumococcal Polysaccharide Capsule during Adherence and Invasion of Epithelial Cells. Infection and Immunity 73:4653–4667.

25. Kadioglu A, Weiser JN, Paton JC, Andrew PW. 2008. The role of Streptococcus pneumoniae virulence factors in host respiratory colonization and disease. Nature reviews Microbiology 6:288–301.

26. Luck JN, Tettelin H, Orihuela CJ. 2020. Sugar-Coated Killer: Serotype 3 Pneumococcal Disease. Frontiers in cellular and infection microbiology 10:613287.

27. Stanley S, Silva-Costa C, Gomes-Silva J, Melo-Cristino J, Malley R, Ramirez M. 2025. CC180 clade dynamics do not universally explain Streptococcus pneumoniae serotype 3 persistence post-vaccine: a global comparative population genomics study. EBioMedicine 117:105781–105781.

28. Trappetti C, van der Maten E, Amin Z, Potter AJ, Chen AY, van Mourik PM, Lawrence AJ, Paton AW, Paton JC. 2013. Site of Isolation Determines Biofilm Formation and Virulence Phenotypes of Streptococcus pneumoniae Serotype 3 Clinical Isolates. Infection and Immunity 81:505–513.

29. Paixão L, Oliveira J, Veríssimo A, Vinga S, Lourenço EC, Ventura MR, Kjos M, Veening J-W, Fernandes VE, Andrew PW, Yesilkaya H, Neves AR. 2015. Host Glycan Sugar-Specific Pathways in Streptococcus pneumonia: Galactose as a Key Sugar in Colonisation and Infection. PLOS ONE 10:e0121042.

30. Robb M, Hobbs JK, Woodiga SA, Shapiro-Ward S, Suits MDL, McGregor N, Brumer H, Yesilkaya H, King SJ, Boraston AB. 2017. Molecular Characterization of N-glycan Degradation and Transport in Streptococcus pneumoniae and Its Contribution to Virulence. PLOS Pathogens 13:e1006090.

31. Hardy GG, Caimano MJ, Yother J. 2000. Capsule Biosynthesis and Basic Metabolism in Streptococcus pneumoniae Are Linked through the Cellular Phosphoglucomutase. Journal of bacteriology 182:1854–1863.

32. Heß N, Waldow F, Kohler TP, Rohde M, Kreikemeyer B, Gómez-Mejia A, Hain T, Schwudke D, Vollmer W, Hammerschmidt S, Gisch N. 2017. Lipoteichoic acid deficiency permits normal growth but impairs virulence of Streptococcus pneumoniae. Nature communications 8:2093–13.

33. Wu K, Huang J, Zhang Y, Xu W, Xu H, Wang L, Cao J, Zhang X, Yin Y. 2014. Novel Protein, RafX, Is Important for Common Cell Wall Polysaccharide Biosynthesis in Streptococcus pneumoniae: Implications for Bacterial Virulence. Journal of bacteriology 196:3324–3334.

34. Hyams C, Camberlein E, Cohen JM, Bax K, Brown JS. 2010. Streptococcus pneumoniae Capsule Inhibits Complement Activity and Neutrophil Phagocytosis by Multiple Mechanisms. Infection and Immunity 78:704–715.

35. Iyer R, Baliga NS, Camilli A. 2005. Catabolite Control Protein A (CcpA) Contributes to Virulence and Regulation of Sugar Metabolism in Streptococcus pneumoniae. Journal of Bacteriology 187:8340–8349.

36. Lobley RW, Burrows PC, Warwick R, Dawson DJ, Holmes R. 1990. Simultaneous assessment of intestinal permeability and lactose tolerance with orally administered raffinose, lactose and L-arabinose. Clinical science (1979) 79:175–183.

37. Marion C, Aten AE, Woodiga SA, King SJ. 2011. Identification of an ATPase, MsmK, Which Energizes Multiple Carbohydrate ABC Transporters in Streptococcus pneumoniae. Infection and Immunity 79:4193–4200.

