## Supplemental Material for "Disruption of *Streptococcus pneumoniae gtfA* is associated with increased nasopharyngeal bacterial burden in murine models"

### SUPPLEMENTARY TABLES

**SUPPLEMENTARY TABLE 1.** Nucleotide mutations attributed to GtfA premature stop codons. Twenty unique premature stop codon positions were identified across the GtfA cohort (n=248) and a representative of each, along with the nucleotide mutation generating the stop codon is detailed below.

| Representative Isolate Sequence | position of premature stop (aa) | Position of nucleotide mutation (bp) | Nucleotide change | Number of isolates |
| --- | --- | --- | --- | --- |
| GPS_NP_7137 | 100 | 297 | G --> T | 1 |
| GPS_US_PATH4366 | 108 | 322 | A --> T | 1 |
| GPS_ZA_CARRIAGE_SP651 | 149 | 447 | C --> A | 1 |
| GPS_AR_14210 | 276 | 828 | G --> A | 1 |
| GPS_KH_COMRU625 | 361 | 1081 | C --> T | 1 |
| GPS_RU_85611 | 392 | 1174 | G --> T | 1 |
| GPS_GM_2324_R1 | 409 | 1225 | C --> T | 1 |
| GPS_KH_COMRU1 | 410 | 1228 | C --> T | 1 |
| GPS_KH_COMRU743 | 465 | 13393 | C --> T | 2 |
| GPS_BR_0740_08 | 4 | 10 | C --> T | 3 |
| GPS_ZA_1100 | 216 | 647 | T --> G | 4 |
| GPS_TH_BK_0317 | 242 | 724 | C --> T | 4 |
| GPS_FR_34493 | 467 | 1399 | C --> T | 5 |
| GPS_MW_C14797 | 161 | 481 | C --> T | 6 |
| EMORY1107 | 369 | 1045 | C --> T | 10 |
| GPS_NP_6899 | 390 | 1168 | G --> T | 17 |
| 5541552_3368134_896 | 114 | 342 | G --> A | 22 |
| GPS_GM_0341 | 67 | 201 | G --> A | 45 |
| GPS_AR_14112 | 118 | 353 | G --> A | 122 |

### SUPPLEMENTARY FIGURE LEGENDS

**Supplementary Figure 1. Global Pneumococcal Sequencing (GPS) project database metadata.** A snapshot of the Global Pneumococcal Sequencing (GPS) project database was downloaded on 21/06/2024 {Gladstone, 2019 #7}. This consisted of 20,824 pneumococcal whole genome sequences and corresponding metadata. **(A)** depicts the breakdown of isolate numbers within the database regarding their *in silico* serotype and the clinical manifestation of the patients from which isolates were collected. The number of isolates collected in each year are presented in **(B),** and the continents from which the 20,824 isolates were collected are shown in **(C).**

**Supplementary Figure 2. Further comparison of GPS project database *in silico* serotype and year of isolation metadata.** The same metadata for the GPS project database snapshot as described in **Supplementary Figure 1** was used. The *in silico* serotype of each isolate and the year in which they were collected are presented. Colours indicate the different years of collection between 1989 and 2018, and serotypes are displayed along the X-axis.

**Supplementary Figure 3. Second most abundant position for putative GtfA loss-of-function truncation via missense.** The number of isolates with premature stops identified at each residue for GtfA are presented in **(A)**. The black shaded bar in (**A**) illustrates the second most abundant position for a premature stop in GtfA to occur, residue 67. **(B)** shows the in-silico sequence type (ST) of the 45 isolates with premature stops at gtfA residue position 67, **(C)** depicts the clinical manifestation of the patients these isolates were collected from, **(D)** shows the continent they were isolated from and **(E)** illustrates the year that they were collected. The colours in plots

**B-D** represent the serotype of each of the isolates, with serotype 6A (red) making up the majority of isolates with premature stops at residue 67.

**Supplementary Figure 4. Non-full-length alignments of Raffinose family Oligosaccharide utilisation genes across the GPSC dataset.** Putative loss-of-function variants due to non-full-length alignments in the Raffinose family Oligosaccharide utilisation system were identified among 20,824 isolates in the GPSC dataset. Non-full-length gene alignments were confirmed not to coincide with contig boundaries. Each point represents the alignment length for one isolate as a percentage of the corresponding D39 gene length. Data is presented as a violin plot with the median percentage alignment shown as red lines.

**Supplementary Figure 5. Non-full-length alignments generated by truncation or frameshift are most abundant for RafR in serotype 23F strains.** The unique RafR alignment regions over the 286 residues of this protein, along with the number of isolates possessing them are presented in **(A)**. The black shaded bar in (**A**) illustrates the most abundant truncated form of RafR, spanning residues 1-166. **(B)** Shows the *in silico* sequence type (ST) of the 494 isolates with this most abundant form of truncated RafR. Rare sequence types were classed as those with one isolate and are presented in the ‘Other’ column. **(C)** Depicts the clinical manifestation of the patients these isolates were collected from, **(D)** shows the continent they were isolated from and **(E)** illustrates the year that they were collected. The colours in plots **B-D** represent the serotype of each of the isolates, with serotype 23F making up the majority of isolates possessing this form RafR.

### SUPPLEMENTARY FIGURES

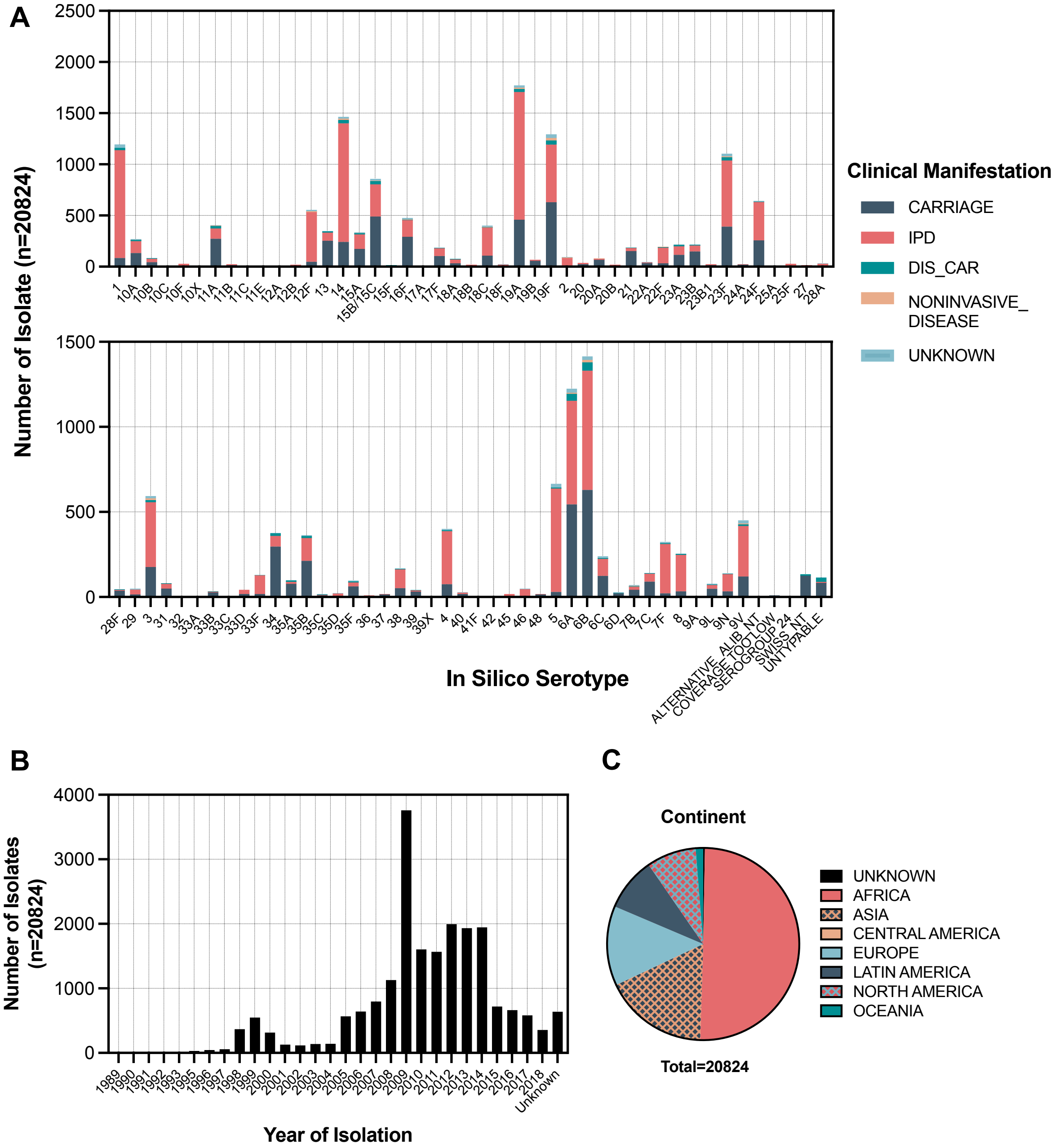


SUPPLEMENTARY FIGURE 1

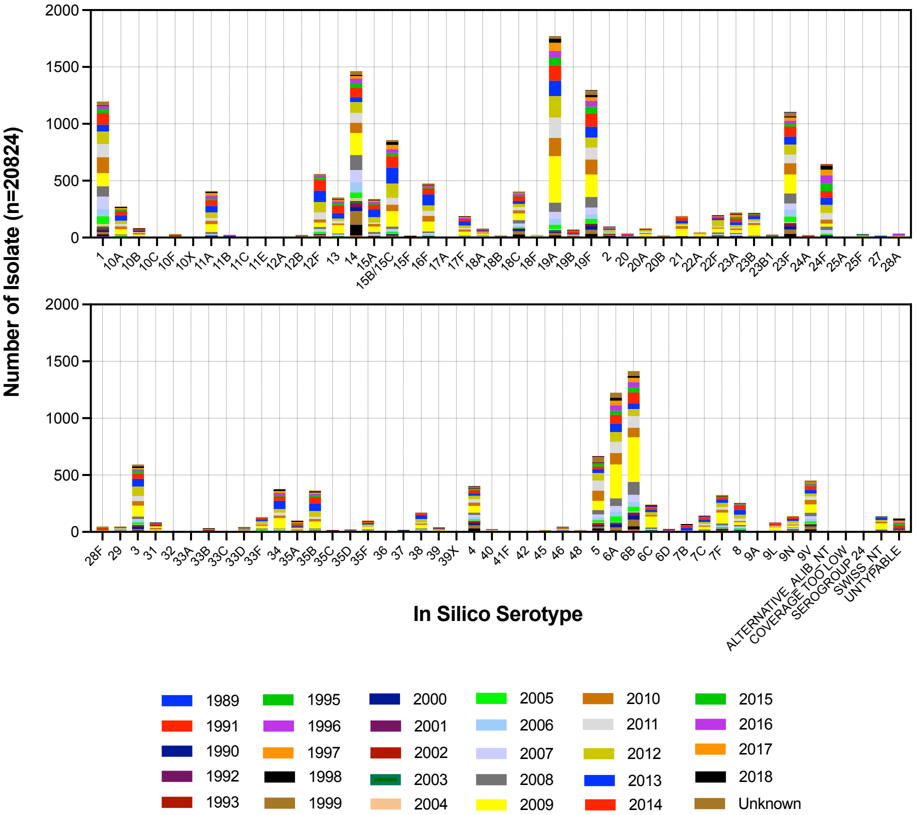


SUPPLEMENTARY FIGURE 2

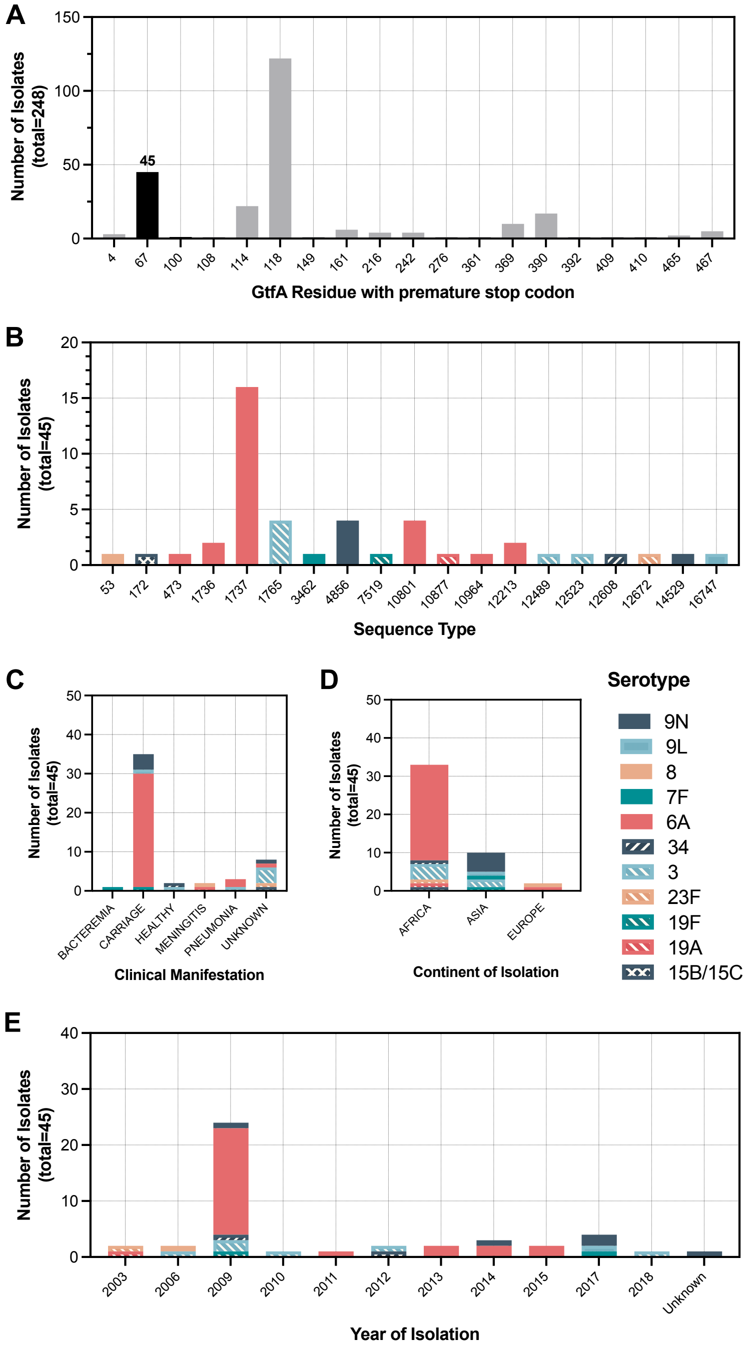


SUPPLEMENTARY FIGURE 3

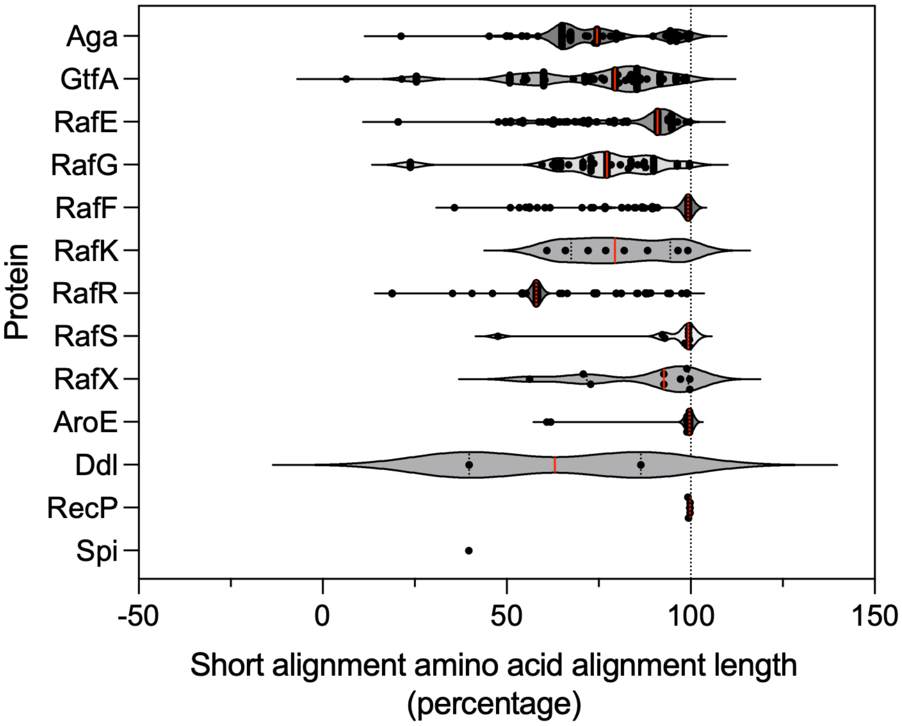


SUPPLEMENTARY FIGURE 4

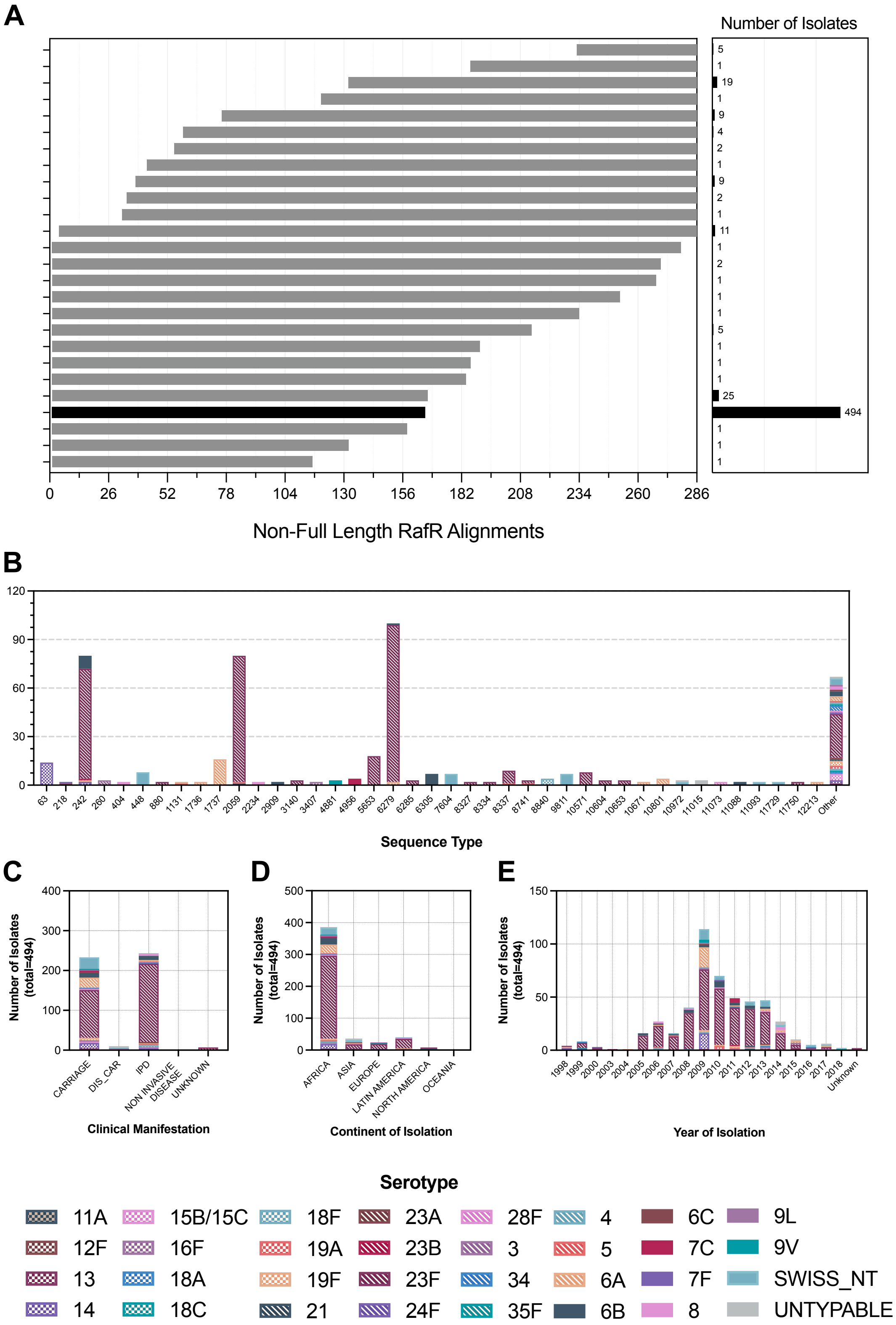


SUPPLEMENTARY FIGURE 5
